# HemoPImod2: Prediction of Hemolytic Potency of Chemically Modified Peptides

**DOI:** 10.64898/2026.12.09.772544

**Authors:** Anand Singh Rathore, Dev Raj Verma, Sahil Raina, Gajendra P.S. Raghava

## Abstract

Chemical modification improves the stability and pharmacokinetics of therapeutic peptides, including venom-derived peptides, but its effect on hemolytic toxicity is hard to predict. Existing predictors either ignore modifications or perform binary classification only. We present HemoPImod2, a method for quantitatively predicting *HC*_50_, the concentration causing 50% hemolysis of red blood cells, directly from sequence for peptides carrying N-terminal acetylation, C-terminal amidation, D-amino acid substitutions, and cyclization. We curated 1,924 modified peptides with experimental *HC*_50_ values from Hemolytik2.0 and DBAASP v3. We developed models to predict *HC*_50_ values from peptide sequences using sequence-composition features and chemical descriptors. We also evaluated protein and chemical language models (PLMs and CLMs) for quantitative prediction of hemolytic activity. The best-performing model based on chemical descriptors achieved a Pearson correlation coefficient (*R*) of 0.600, rising to 0.625 after permutation feature selection. To compare different molecular representations on a common benchmark, we generated 3D structures of 1,100 peptides using PEPstrMOD2, which supports only limited chemical modifications. Structure-derived Mordred descriptors performed best (*R* 0.654), followed by chemical descriptors (*R* 0.639; 0.645 after feature selection) and sequence features with modification flags (*R* 0.593); unmodified sequence descriptors performed lowest (*R* 0.556 for DPC). However, structure prediction was computationally demanding and feasible for only about 57% of the modified peptides. In a case study of 28 unseen engineered venom-derived peptide analogs, HemoPImod2 achieved 100% directional agreement with experimental reductions in toxicity. The best-performing models are deployed via HemoPImod2 web server (https://webs.iiitd.edu.in/raghava/hemopimod2/) and Python package.

**Highlights:**

- HemoPImod2 quantitatively predicts *HC*_50_ of modified peptides from sequence alone.
- Chemical descriptors (*R* = 0.625) outperform protein and chemical language models.
- Structure based descriptors (*R* = 0.645) rival 3D-structure models (*R* = 0.654) on *HC*_50_.
- Explicit modification flags consistently improve sequence-based *HC*_50_ models.
- 100% directional agreement on 28 venom analogs; web server and Python package.

## 1. Introduction

Nature has been working for many millions of years to perfect animal venoms as chemical weapons. Venoms are found across evolutionarily diverse groups such as snakes, scorpions, cone snails, bees, and wasps. Venom mixtures are highly refined to rapidly and effectively target critical physiological functions. Surprisingly, the exact qualities that make venom deadly high target specificity, metabolic stability, and sub-nanomolar affinity- also make it valuable for medicine. Over the past few decades, scientists have turned these dangerous toxins into life-saving drugs, completely reshaping modern healthcare. Breakthrough drugs like Captopril and Enalapril^1^, which revolutionized the management of hypertension, were direct molecular blueprints modeled on bradykinin-potentiating peptides from the Brazilian viper (*Bothrops jararaca*). Similarly, the antiplatelet drug Eptifibatide (Integrilin) was an engineered analog of a barbourin toxin found in the southeastern pygmy rattlesnake^2^, while Ziconotide (Prialt), an intrathecal therapeutic for severe chronic pain, is a synthetic replica of an ω-conotoxin from the marine cone snail (*Conus magus*)^3^. These examples highlight the therapeutic potential of natural toxic arsenals and provide early proof of concept for the broader field of peptide design.

Following the success of venom-derived therapies, peptide drugs fill a distinct and important role in modern pharmacology. They bridge the gap between monoclonal antibodies and traditional small molecules, combining precise target affinity and high potency with straightforward chemical synthesis. This balance has fueled rapid expansion across metabolic, cardiovascular, and oncological medicine, a trajectory recently accelerated by the breakthrough success of GLP-1 receptor agonists^4^. To support this clinical pipeline, researchers use specialized, curated therapeutic databases such as DrugBank^5^, THPdb^6,7^, SATPdb^8^, DBAASP^9^, APD3^10^, and CancerPPD^11^. By centralizing validated structural, biological, and physicochemical data, these repositories provide the foundational evidence needed to streamline candidate discovery and drug design.

In parallel to experimental advances, various *in silico* methods have been developed to accelerate peptide discovery and optimization, including predictors for antimicrobial peptides (AMPScanner^12^, AntiBP3^13^, CAMPR3^14^), anticancer peptides (MLACP 2.0^15^, ACPred^16^, AntiCP^17,18^), cell-penetrating peptides (CellPPD^19^, SkipCPP-Pred^20^, CPPpred-RF^21^), antiviral peptides (AVPpred^22^, AntiVPP^23^, ENNAVIA^24^), topical peptides^25^, and pharmacokinetic properties such as peptide half-life prediction^26,27^. Together, these computational resources have made significant progress toward peptide identification, functional annotation, and preclinical therapeutic discovery. Despite these advances, computational developability assessment for peptides lags behind the mature well-established frameworks for small molecules. While absorption, distribution, metabolism, excretion, and toxicity (ADMET) profiling is standard practice in conventional drug design, analogous pipelines for peptides remain underdeveloped due to their complex conformational landscapes, structural flexibility, and distinct pharmacokinetics. Consequently, robust computational platforms that extend small-molecule developability principles to non-canonical and chemically modified peptides are urgently needed to elucidate how specific structural modifications affect therapeutic viability.

This developability bottleneck is particularly evident when balancing pharmacological stability against systemic safety. Native, unmodified peptides are rarely suitable as therapeutics since they are easily degraded by proteases, eliminated quickly by the kidneys, and often have poor permeability across cell membranes^28,29^. Furthermore, many of nature’s most potent therapeutic candidates are inherently cytolytic. A classic example is melittin, a 26-amino-acid linear peptide making up over 50% of European honeybee (*Apis mellifera*) venom^30^. Melittin has an ability to destroy solid tumors and multidrug-resistant superbugs, but its hemolytic nature causes systemic toxicity and tissue damage, rendering the wild-type peptide clinically unusable. Similarly, mastoparan, a cationic peptide toxin isolated from wasp venom, demonstrates potent pro-apoptotic activity against leukemia and breast carcinoma cell lines, but triggers severe hemolytic lysis^31^. In the class reptilia, crotalicidin, a cytotoxic peptide from the South American rattlesnake (*Crotalus durissus terrificus*), possesses highly desirable antiprotozoal properties against neglected tropical diseases, yet its therapeutic window is tightly bottlenecked by its baseline toxicity to human erythrocytes. The source organisms, clinical liabilities, engineering strategies, and therapeutic indications for these prominent venom-derived peptides are systematically summarized in Table 1^1–3,30–33^.

**Table 1:**
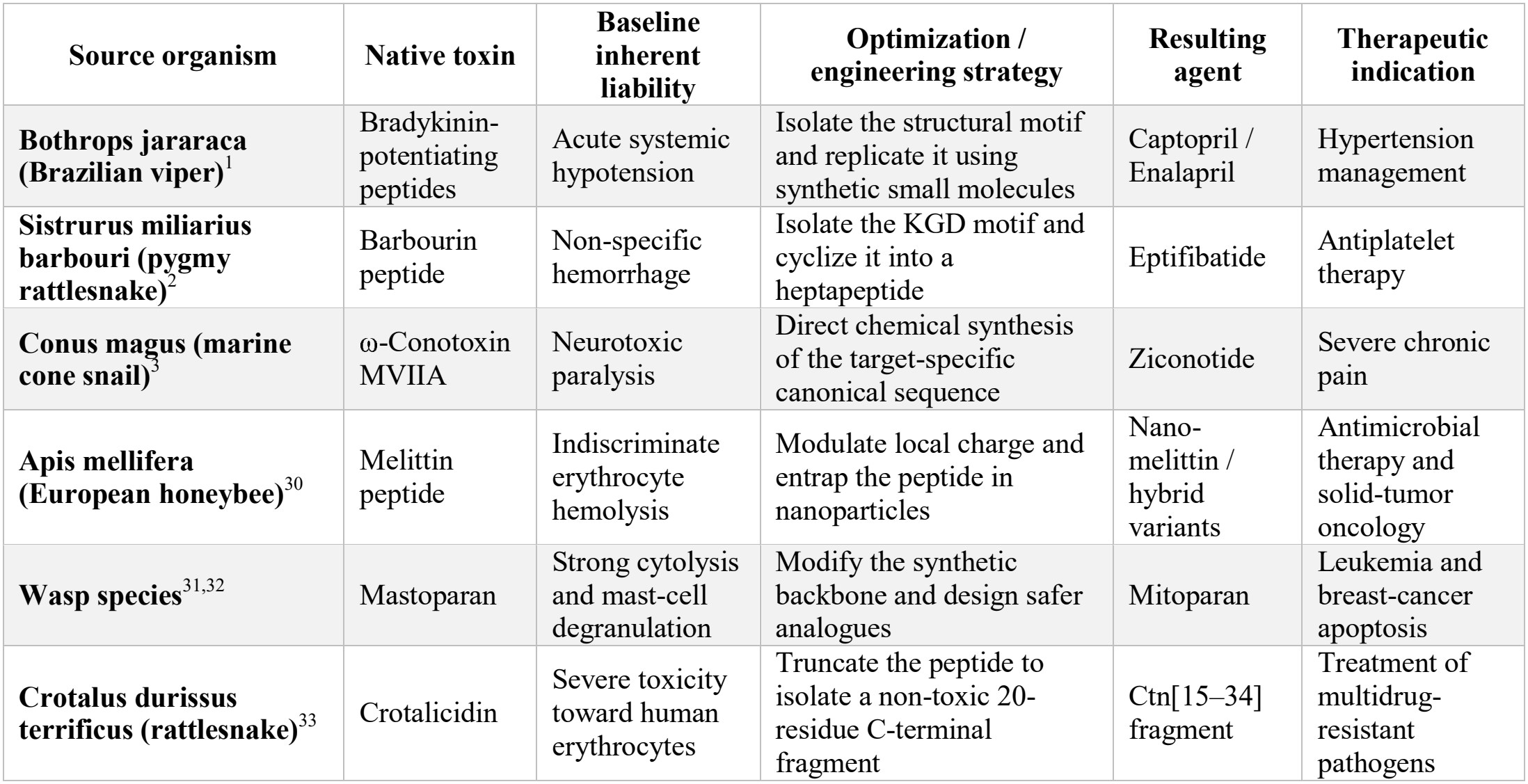
Representative examples of natural venom-derived toxins, their clinical derivatives, and engineered non-hemolytic therapeutic variants.

To overcome these natural evolutionary constraints, candidate peptides are routinely engineered using rational chemical modifications, including N-terminal acetylation, C-terminal amidation, D-amino acid incorporation, macrocyclization, backbone N-methylation, and lipid or polymeric conjugations like PEGylation and acylation. The following structural modifications increase proteolytic stability, bioavailability within tissues, and the circulating half-life^34^. Functionally, hemolytic peptides depend on a finely balanced hydrophobic face to wedge themselves into and rupture erythrocyte membranes. This is a function that can be manipulated by altering certain structural features through chemical engineering. In the case of mastoparan structural analogs, such as Mitoparan, chemical modification of the peptide structure decreases its affinity for erythrocytes but maintains cytotoxicity against cancer cells^32^. In the case of crotalicidin, researchers isolated a specific 20-mer fragment, Ctn[15-34]; this engineered variant completely lacks the hemolytic toxicity of the parent toxin but retains potent antimicrobial and antifungal activity^33,35^. Furthermore, charge modification such as substituting bulky hydrophobic residues like leucine or phenylalanine with positively charged lysine is widely employed to fine-tune peptide amphipathicity and topology, thereby reducing hemolytic activity and steering candidates safely away from host blood cells.

Although chemical modifications enhance pharmacokinetic profiles, they also alter key physicochemical attributes, such as net charge, overall hydrophobicity, and spatial amphipathicity, which dictate both therapeutic potency and cellular toxicity. Among off-target safety risks, erythrocyte membrane disruption represents a frequent clinical hurdle; fortunately, it can be readily identified and quantified early in development using high-throughput in vitro hemolysis assays. Hemolysis assays require only hours, establishing the *HC*_50_ value as the standard first-pass filter for membrane-disruptive cytotoxicity^36,37^. However, this bottleneck is exceptionally difficult to manage; the structural traits driving lysis, namely, a net positive charge and amphipathic residue topology, are identical to those driving the potency of antimicrobial^38^ and cell-penetrating peptides^39,40^. Minimizing hemolytic risk without sacrificing intended biological activity is therefore an iterative challenge that resurfaces during every round of chemical optimization.

Over the past decade, numerous machine learning methods have been developed to predict various aspects of peptide toxicity, including general toxicity^41–43^, neurotoxicity^44–46^, ion-channel-impairing toxicity^47,48^, and allergenicity^49,50^. Likewise, several computational models have been proposed specifically for hemolytic toxicity prediction, including HemoPI and its updated version HemoPI2, which introduced the first regression models for predicting hemolytic concentration (*HC*_50_)^51,52^, as well as HemoPred^53^, HLPpred-Fuse^54^, HAPPENN^55^, HemoNet^56^, AMPDeep^57^, EnDL-HemoLyt^58^, HemoDL^59^, HemoFuse^60^, and HemPepPred^61^. Together with curated resources such as Hemolytik^36^ and Hemolytik2.0^37^, these tools have become valuable resources for peptide safety assessment. However, nearly all existing predictors including HemoPI2^52^ and HemPepPred^61^ were developed exclusively on canonical L-amino acid sequences (with HemPepPred further restricted to short peptides of ≤ 6 residues). When applied to modified peptides, sequence-only tools strip modification context and treat analogs as their unmodified parent sequences, overlooking the chemical edits engineered to tune therapeutic safety.

However, nearly all existing predictors share a fundamental limitation: they were developed and validated using datasets composed exclusively of the twenty canonical L-amino acids. Consequently, chemically modified peptides bearing D-amino acids, terminal modifications, cyclization, stapling, or non-natural residues are either rejected by these tools or treated as their unmodified counterparts, thereby overlooking the very chemical modifications intended to improve therapeutic performance.

To address modified peptides, Kumar et al.^62^ developed HemoPI-MOD, a fingerprint-based random forest binary classifier trained on 583 modified peptides using 3D PDB structures as input. While HemoPI-MOD demonstrated the feasibility of modeling modified peptides, it was restricted to binary classification, required pre-computed 3D structures, and was trained on a substantially smaller dataset than is now available in Hemolytik2.0^37^. Crucially, it did not evaluate whether explicit SMILES, 3D coordinates, or modern language models could better capture these structural shifts. Furthermore, representing modified peptides remains challenging; conventional FASTA cannot encode non-canonical residues, while formats like HELM v2.0^63^ and BILN^64^ are overly complex for routine bioinformatics. The recently introduced MAP (Modification and Annotation in Proteins) format^65^ solves this by offering a lightweight, machine-readable FASTA extension that can be converted into sequence, SMILES, and 3D structural representations.

To bridge these gaps, we present HemoPImod2, the first quantitative regression framework for predicting the hemolytic potency (*HC*_50_) of chemically modified peptides. We systematically evaluated three complementary molecular representations: sequence-based descriptors, chemical representations (Morgan, Mordred, and RDKit), and PEPstrMOD2-derived 3D structural descriptors. We benchmarked these alongside both conventional machine learning algorithms and state-of-the-art protein and chemical language models. By bringing these different representations together, HemoPImod2 offers the first systematic look at how molecular features affect hemolytic toxicity prediction, providing a practical, quantitative screening workflow(Figure 1).

**Figure 1.**
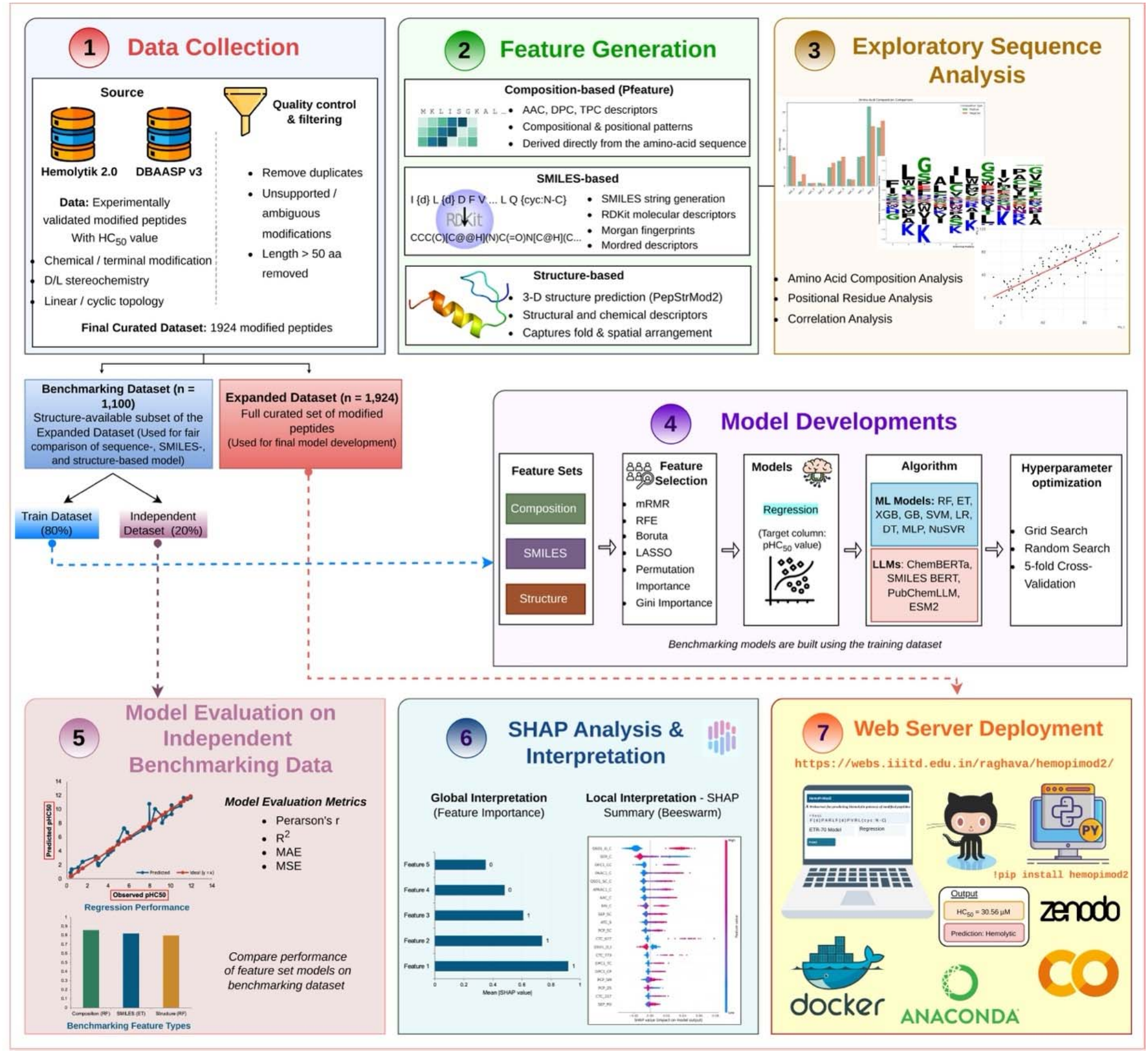
Workflow of the HemoPImod2 study, from peptide curation and multi-representation feature generation (1–3) through model training, independent benchmarking, and SHAP-based interpretation (4–6) to web server deployment (7).

## 2. Materials and Methods

### 2.1 Dataset curation and dataset definition

#### 2.1.1 Data sources and initial curation

A comprehensive dataset of chemically modified peptides with experimentally reported hemolytic activity was compiled from Hemolytik2.0^37^ and DBAASP v3^9^. Hemolytik2.0 provides hemolytic activity data together with information on terminal modifications, D/L stereochemistry, and linear or cyclic topology, whereas DBAASP v3 provides a complementary collection of antimicrobial peptide records with modification-related annotations. Following the curation strategy used in HemoPI2^52^ and HemPepPred^61^, these resources were supplemented with additional modified-peptide records collected from the literature. This resulted in an initial pool of 7,546 chemically modified peptides with reported *HC*_50_ values. All concentration measurements reported in μg/mL were converted to micromolar (μM) units according to Equation (1):

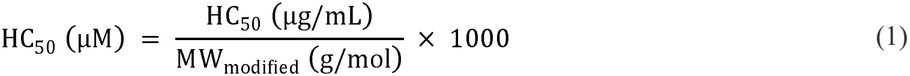

where MW_modified_ denotes the exact molecular weight of each chemically modified peptide calculated from its reconstructed chemical structure using RDKit. Across the raw collection, peptides exhibited 873 distinct chemical modification types, most of which occurred in very few entries. Not all modifications present in the initial collection could be reliably incorporated into the computational framework. Therefore, the dataset was restricted to modifications that could be reconstructed explicitly as chemical structures and subsequently converted to SMILES using RDKit^66^. To ensure reliable structure reconstruction and sufficient representation, we retained only the four most abundant, explicitly reconstructable modification classes such as N-terminal acetylation, C-terminal amidation, D-amino acid substitutions, and cyclization. We excluded rare modifications and non-canonical residue entries lacking explicit numerical *HC*_50_ values, and duplicates (canonical sequence + modification annotation). Peptides longer than 50 residues were also removed, consistent with the length convention used in previous hemolytic peptide prediction studies. This pipeline yielded a final curated dataset of 1,924 unique chemically modified peptides (1,075 from Hemolytik2.0 and 849 from DBAASP v3), including 248 peptides that share the same primary amino acid sequence as another entry but differ in stereochemistry, cyclization, or terminal modification.

#### 2.1.2 Dataset Categorization

The complete set of 1,924 curated peptides was designated the Expanded Dataset and represents the full collection used for development of the final prediction models. Because PEPstrMOD2^67^ currently supports structure prediction for only a subset of the modifications represented in the Expanded Dataset, three-dimensional structures could be generated for 1,100 peptides. These structure-available peptides formed a subset of the Expanded Dataset and were designated the Benchmarking Dataset. The Benchmarking Dataset was used to conduct a controlled comparison of different molecular representations, including descriptor-based (sequence/composition, chemical, structural) and language models (chemical and protein), for quantitative prediction of *pHC*_50_. The Expanded Dataset was subsequently used to develop the final structure-independent models using the complete collection of curated modified peptides.

#### 2.1.3 *HC*_50_ transformation and regression target

For regression analysis, *HC*_50_ values reported as >1000 μM were capped at 1000 μM to obtain a usable point estimate. The *HC*_50_ values were then transformed to their negative base-10 logarithm according to Equation (2):

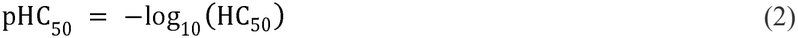

The resulting pHC50 values served as the continuous target variable across all regression models, where higher pHC50 values indicate greater hemolytic potency (lower HC50). This logarithmic transformation is standard in bioinformatics and cheminformatics for stabilizing variance in quantitative bioactivity modeling^68–70^.

#### 2.1.4 Training and unseen independent sets

The Benchmarking Dataset and Expanded Dataset were each split into training and independent unseen sets at an 80:20 ratio.

- **Benchmarking Dataset (*n* = 1,100):** 905 training peptides and 195 independent test peptides.
- **Expanded Dataset (*n* = 1,924):** 1,539 training peptides and 385 independent test peptides.

The 80% training portion was used exclusively for feature selection, model development, hyperparameter optimization, and five-fold cross-validation. The 20% independent portion was kept completely unseen throughout these procedures and was used only for the final evaluation of the selected models. Model selection during development was primarily based on Pearson correlation coefficient (*R*), with other regression metrics used as complementary measures. Following identification of the preferred molecular representations and modeling strategies, the corresponding final models were developed using the Expanded Dataset to maximize the use of the available chemically modified peptide data and support deployment.

### 2.2 Modification annotation with the MAP format

All modified peptides were annotated using the MAP format^65^, a recently proposed extension of the FASTA format that enables chemical modifications to be represented directly within the peptide sequence using standardized, human-readable tags. For example, the N-terminal acetylated and C-terminal amidated analog of the human antimicrobial peptide LL-37, *FKRIVQLLKKLLR{nt:Acet}{ct:Amid}* is represented as a single MAP-annotated sequence, where *{nt:Acet}* denotes N-terminal acetylation and *{ct:Amid}* denotes C-terminal amidation. This notation provides an unambiguous and machine-readable representation of peptide modifications while preserving sequence readability. An example of such a modified peptide has been reported for cationic amphipathic analogs of LL-37^71^. Using MAP as the common annotation format ensured that the same modification information was propagated across all three downstream feature-generation pipelines: sequence/composition, chemical, and three-dimensional structure. This eliminated inconsistencies in modification encoding and enabled a fair comparison of different molecular representations for predicting hemolytic toxicity.

### 2.3 Composition-based feature generation

For the composition-based features, peptides were converted into numerical descriptors using the Pfeature toolkit^72^, which is specifically designed to compute features for peptides containing non-natural and chemically modified residues. The generated descriptors included amino acid composition (AAC), dipeptide composition (DPC), tripeptide composition (TPC), and physicochemical property composition (PCP), with the vector size of the feature families listed in Supplementary Figure S1. In present dataset, 275 peptides (14.3%) contain at least one D-residue (2,062 D-residues in total), 1,705 are C-terminally amidated, 117 are head-to-tail cyclised, 90 are N-terminally acetylated, and 248 peptides share a residue sequence with at least one other entry while differing only in stereochemistry or terminal modification. However, under Pfeature a peptide and its modified analogue receive identical descriptor vectors, as do an amidated peptide and its free-acid counterpart. Hence, in addition to the standard Pfeature descriptors, we added modification flags that encode which modifications a peptide carries. Therefore, we derived additional descriptors from the MAP annotation, which encodes per-residue chirality (*{d}*) and molecule-level stereochemical information. Stereochemical composition was summarised by the total D– and L-residue counts, the D-residue ratio [Equation 1], giving 3 features. Terminal modifications were encoded with binary flags, adding to the 4 binary descriptors as well. 7 new identifiers were added to the existing features. Examples are shown in the Supplementary Table S1.

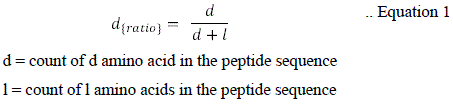

### 2.4 SMILES and chemical descriptor generation

MAP-annotated peptide sequences were converted into chemically explicit SMILES representations using a Python pipeline developed with the RDKit cheminformatics library^66^. Each peptide was first parsed to identify the amino acid sequence along with all annotated modifications, including terminal modifications (acetylation and amidation), D-amino acid substitutions, and cyclization. Natural amino acids and supported modified residues were represented using predefined molecular templates stored in a modification library. Individual residue molecules were sequentially assembled by forming peptide bonds between adjacent residues, thereby reconstructing the complete peptide. Terminal modifications were incorporated using modified terminal residue templates, whereas D-amino acid substitutions were generated by assigning the corresponding stereochemistry to the α-carbon atoms. Head-to-tail and disulfide-bond cyclizations were subsequently introduced by creating the appropriate covalent bonds between the corresponding atoms. The resulting molecular structures were sanitized, stereochemistry was verified, and canonical isomeric SMILES strings were generated using RDKit.

The generated SMILES representations were used to calculate three groups of chemical descriptors. RDKit descriptors captured fundamental molecular properties, including atom composition (e.g., heavy atoms, heteroatoms, and valence electrons), bond characteristics (e.g., rotatable and amide bonds), hydrogen-bonding capacity, ring-system composition, topological indices, and three-dimensional shape descriptors such as principal moments of inertia, radius of gyration, spherocity index, and molecular planarity. Morgan fingerprints (2048-bit, circular fingerprints) encoded local atomic environments and molecular substructures for similarity-based representation^73^. Mordred descriptors^74^ provided a comprehensive set of constitutional, topological, geometrical, electronic, physicochemical, and three-dimensional molecular descriptors. The complete list of RDKit and Mordred descriptors is provided in Supplementary Table S1.1.

### 2.5 Structure prediction and structural descriptor generation

Three-dimensional structures of the chemically modified peptides were predicted using PEPstrMOD2, the updated version of PEPstrMOD^75^, which models peptides containing natural and chemically modified residues. Structure prediction was performed using the official PEPstrMOD2^67^ Docker implementation (https://hub.docker.com/R/salonirara/pepstrmod2). Because PEPstrMOD2 currently supports force-field parameters for only a subset of the modifications represented in the curated dataset, structures could be generated for 1,100 of the 1,924 peptides. These structure-available peptides constituted the benchmarking dataset and were used to compare molecular representations.

The predicted PDB structures were processed using a Python pipeline developed with Biopython, NetworkX, and scikit-learn. A total of 208 structure-derived descriptors were calculated from each PDB structure to capture complementary aspects of peptide architecture. These descriptors included atomic and residue composition, physicochemical properties such as net charge, molecular weight, and isoelectric point, backbone conformation (φ, ψ, and ω torsion angles and Ramachandran statistics), inter-residue distances, global shape parameters (radius of gyration, principal moments, asphericity, and end-to-end distance), Cα–Cα distance-matrix statistics, residue contact-map characteristics, solvent-accessible surface area (SASA), hydrophobicity, side-chain conformational properties, hydrogen-bond characteristics, packing density, and secondary-structure composition. Thus, the resulting feature set provided a quantitative representation of the geometry, topology, surface accessibility, residue interactions, and overall three-dimensional organization of the modified peptides.

The predicted PDB structures were further converted into chemical SMILES representations to obtain a structure-derived representation of the complete modified peptide molecule. These SMILES explicitly retain the chemical modifications present in the modeled structures and were subsequently used to generate three types of chemistry-based representations: Mordred molecular descriptors, RDKit descriptors, and Morgan fingerprints. Mordred and RDKit descriptors were used to quantify physicochemical, topological, electronic, and molecular surface properties, whereas Morgan fingerprints provided a hashed representation of local molecular substructures. These chemistry-based features were generated for the same 1,100-peptide Benchmarking Dataset, allowing direct comparison with the structure-based descriptors under matched conditions.

### 2.6 Feature selection

Feature selection was performed using the training data (80%) within the five-fold cross-validation framework. Various feature-selection strategies were applied independently and compared: minimum-redundancy-maximum-relevance (mRMR)^76^, recursive feature elimination (RFE), the Boruta all-relevant selection algorithm^77^, permutation importance, Gini importance derived from tree-based ensemble^78^, and L1-regularized (Lasso) selection^79^. Feature selection was strictly done within the five-fold cross-validation loop on the 80% training split, in each iteration, feature importance rankings were computed exclusively from the four training folds, and the resulting top-*k* subset was used to predict the held-out validation fold. For final evaluation on the strictly unseen 20% independent validation. Candidate feature subsets and corresponding models were compared on cross-validation performance, primarily using the Pearson correlation coefficient (R), and the best-performing model was selected for deployment. The independent set was used only for the final evaluation of the selected models.

### 2.7 Model development

A diverse panel of supervised machine learning algorithms was evaluated independently for each molecular representation and feature-selection strategy. Initially, all regression models were trained using their default parameters to establish baseline performance. The evaluated algorithms included Random Forest (RF), ExtraTrees (ET), XGBoost (XGB), Gradient Boosting (GB), Support Vector Machine (SVM), Decision Tree (DT), Multilayer Perceptron (MLP), nu-support vector regression (NuSVR), AdaBoost, Bagging, and other standard machine learning methods implemented using Python Scikit-learn library^80^. In addition, pretrained CLMs (ChemBERTa-77M-MTR, ChemBERTa-100M MLM, SMILES BERT, and PubChemLLM) and the ESM2 protein language model were evaluated as end-to-end prediction models. The best-performing conventional machine learning models were subsequently optimized through hyperparameter tuning using five-fold CV. The optimized models were further evaluated on an independent validation set, and the best-performing model for each representation was selected primarily based on the Pearson correlation coefficient (*R*).

### 2.8 Evaluation metrics

Regression models were evaluated primarily on *R*, which measures the strength of the linear relationship between predicted and observed values, with the coefficient of determination (*R*^2^), which quantifies the proportion of variance explained by the model; the mean absolute error (MAE), representing the average absolute prediction error; and the root mean squared error (RMSE), which measures the average prediction error while assigning greater weight to larger errors. These metrics have been thoroughly validated in previous research and remain critical for reliable performance assessment^52,81^. A five-fold CV was performed for model evaluation. In each iteration, the model was trained on four folds and tested on the remaining fold. Predictions obtained from the held-out fold in each iteration were combined to generate a single set of CV predictions covering all samples. Model performance was assessed using a five-fold CV, in which predictions from all test folds were pooled to compute overall performance metrics rather than averaging them across folds. The final optimized models were further evaluated on an independent validation set using the same evaluation metrics.

### 2.9 Statistics and reproducibility

Differences in amino acid composition between hemolytic (*HC*_50_ ≤ 100*μM*) and weakly/non-hemolytic (*HC*_50_ > 100*μM*) peptides were evaluated using two-tailed Student’s t-tests with Benjamini-Hochberg false discovery rate (FDR) correction (*q* < 0.05), while linear relationships between molecular descriptors and *pHC*_50_ were quantified using *R*. Although the large sample size (n = 1,924) provides robustness for comparing group means, residue frequencies are bounded, zero-inflated, and derived from datasets containing related analog series. Accordingly, reported p-values are interpreted as nominal exploratory indicators alongside observed mean differences rather than confirmatory hypothesis tests. For the engineered venom-peptide case study (*n* = 28 paired sequences), paired shifts in predicted *HC*_50_ between native toxins and modified analogs were assessed using a two-sided Wilcoxon signed-rank test, with distributions and fold-changes summarized as medians and interquartile ranges (IQRs). No statistical method was used to predetermine sample size; all curated datasets, feature-generation scripts, and trained models are publicly archived via the HemoPImod2 web server, GitHub, and Zenodo to ensure full reproducibility.

## 3. Results

### 3.1 Exploratory compositional and positional analysis

To examine compositional differences in the Expanded Dataset, peptides were grouped into strongly hemolytic (*HC*_50_ ≤ 100*μM*) and weakly/non-hemolytic (*HC*_50_ > 100*μM*) categories, and amino acid composition (AAC) was compared using two-tailed Student’s t-tests followed by Benjamini–Hochberg false discovery rate (FDR) correction (Figure 2A). Six amino acids differed significantly between the two classes after correction (q < 0.05). Lysine (K) showed the largest difference (q = 1.2 × 10^-15^), with a higher average abundance in non-hemolytic peptides (22.2%) than in hemolytic peptides (17.2%). In contrast, cysteine (C), serine (S), phenylalanine (F), glutamate (E), and threonine (T) were enriched in the hemolytic class (q = 8.5 × 10^-9^, 1.0 × 10^-4^, 5.6 × 10^-3^, 3.7 × 10^-2^, and 3.5 × 10^-2^, respectively). No statistically significant differences were observed for the remaining fourteen amino acids, including leucine (L) and alanine (A), which were among the most abundant residues in both classes. The higher L content observed in the hemolytic peptides may increase overall hydrophobicity and membrane binding, whereas higher K may reduce the same. The enrichment of cysteine and phenylalanine in the hemolytic class is consistent with previous reports on the composition of hemolytic peptides^51,52^.

**Figure 2:**
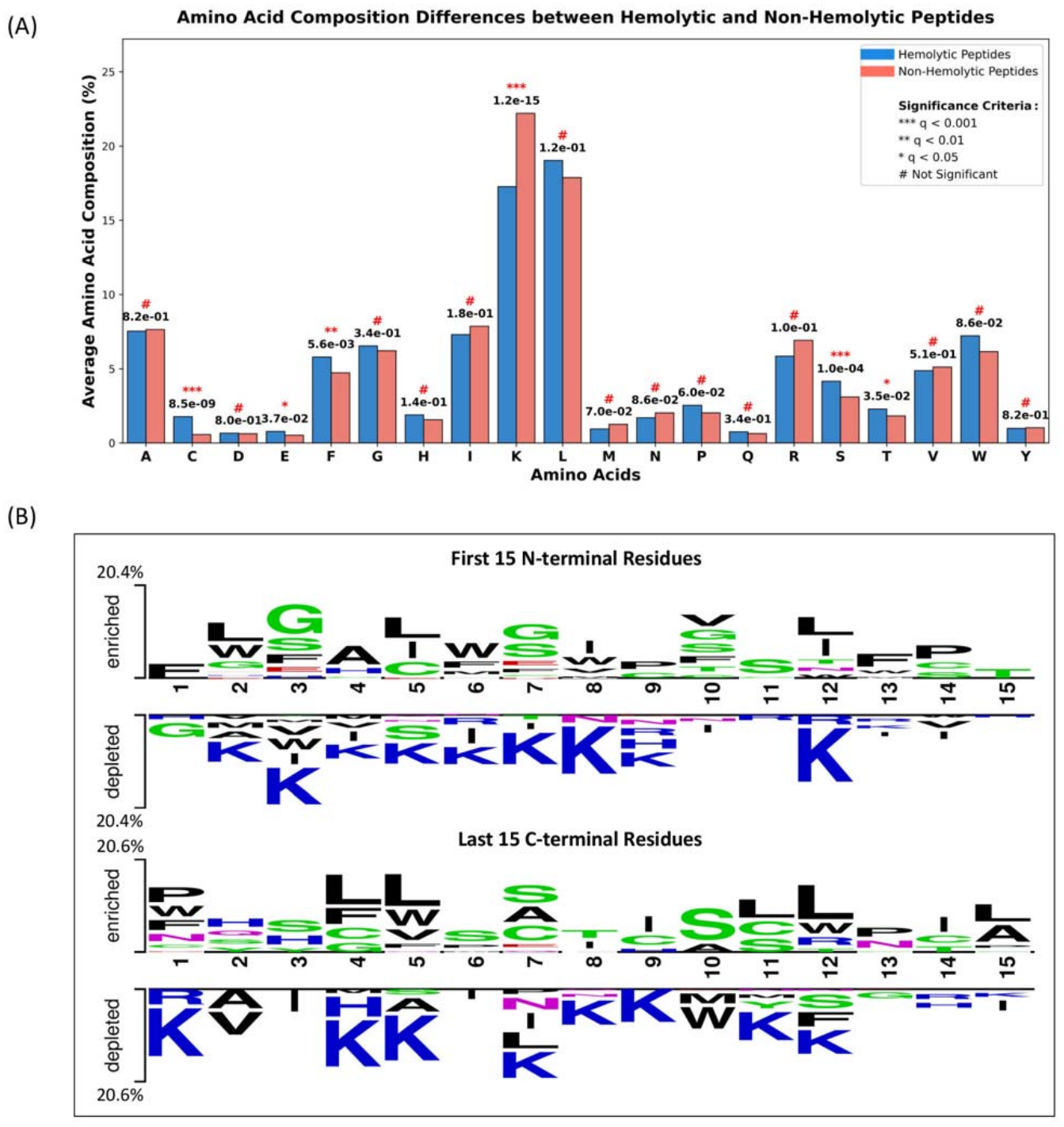
Compositional and positional differences between hemolytic and non-hemolytic modified peptides. (A) Mean amino acid composition of hemolytic versus non-hemolytic modified peptides with FDR-adjusted significance. (B) Two-sample sequence logos showing residue enrichment and depletion within the N- and C-terminal 15 residues.

To investigate whether the compositional differences were localized to specific sequence positions, two-sample sequence logos were generated for the first and last 15 residues of hemolytic and non-hemolytic peptides using Two Sample Logo (Figure 2B). The expanded 15-residue window showed that the reduced lysine content observed in hemolytic peptides was not restricted to the terminal residues but persisted across much of both termini. The strongest depletion occurred at N-terminal position 8 and 12, with additional depletion at positions 2-9, and at C-terminal positions 1, 4, 5, 7, 8, 9, 11, and 12. In contrast, hemolytic peptides displayed position-specific enrichment of hydrophobic and aromatic residues, particularly leucine, phenylalanine, tryptophan, and isoleucine, as well as smaller polar residues such as serine, cysteine, and glycine, at both termini. These observations suggest that the compositional differences between hemolytic and non-hemolytic peptides are distributed across expanded terminal regions rather than being confined to a few residues immediately adjacent to the peptide ends. Because the major modification types investigated in this study, including terminal modifications, D-amino acid substitutions, and cyclization, directly affect terminal regions or their local structural environment, these results further support the importance of incorporating position-dependent sequence descriptors, such as dipeptide and tripeptide composition, in addition to global amino acid composition for predicting hemolytic toxicity.

### 3.2 Correlation analysis

Correlation analysis was performed separately for the Expanded Dataset for sequence– and chemical-derived descriptors and for the Benchmarking Dataset for structure-derived descriptors. Because hemolytic activity was represented as ( ), positive correlations indicate features associated with greater hemolytic potency (lower), whereas negative correlations indicate features associated with reduced hemolytic potency (higher).

Overall, no individual sequence descriptor exhibited a strong linear correlation with (< 0.40), indicating that hemolytic potency is governed by the combined influence of multiple physicochemical and compositional characteristics rather than by a single dominant property.

Nevertheless, several consistent trends were observed. The strongest negative correlations were observed for charge– and hydrophilicity-related physicochemical descriptors, including the compositions of positively charged residues (PCP_PC,*R*= −0.263), basic residues (PCP_BS,*R*= −0.263), and hydrophilic residues (PCP_HL,*R*= −0.260), suggesting that peptides enriched in cationic and hydrophilic residues tend to exhibit lower hemolytic potency. This was supported at the amino acid level, where lysine content (AAC_K) was likewise negatively correlated with *pHC*_50_ (*R*= −0.212). This is consistent with the compositional analysis, in which lysine was the most strongly depleted residue in hemolytic peptides, and suggests that cationic charge, likely driven in large part by lysine, is associated with reduced rather than enhanced hemolytic activity in this set of modified peptides. In contrast, the strongest positive correlations were observed for the composition of neutral residues (PCP_NE and PCP_NE_pH,*R*= 0.251), indicating that a higher proportion of uncharged residues is associated with increased hemolytic potency. Among tripeptide composition descriptors, TPC_NVK (*R*= 0.241), TPC_IDG (*R*= 0.202), and TPC_DGA (*R*= 0.200) showed the strongest positive associations, both of which contain the Asp–Gly (DG) dipeptide motif. Additionally, the advanced physicochemical descriptor PCP_Z3 showed a modest positive correlation (*R*= 0.192).

Among the Mordred descriptors, PEOE_VSA6 showed the strongest positive correlation with *pHC*_50_ (*R*= 0.345), followed by the connectivity descriptors Xc-3dv, Xpc-5dv, Xpc-4dv, and Xpc-6dv (*R*= 0.292–0.315), suggesting associations with molecular charge distribution, connectivity, and topological complexity. In contrast, ATSC7se, ATSC7are, ATSC7pe, ATSC3v, and SsssCH showed the strongest negative correlations (*R*= −0.265 to −0.249). For RDKit descriptors, PEOE_VSA6 again showed the highest positive correlation (*R*= 0.339), followed by SlogP_VSA3, Chi2n, EState_VSA6, and Chi2v, highlighting charge distribution, lipophilicity, connectivity, and electronic properties. Among structure-based descriptors, nonpolar_sasa showed the strongest positive correlation (*R*= 0.313), followed by nonpolar residue content, hydrophobicity, and molecular weight, whereas charged_fraction, charge_density, lysine frequency, average isoelectric point, and contact_order_15.0Å were negatively correlated with *pHC*_50_. The top correlated descriptors from each feature category are summarized in Table 2, and complete correlation with descriptor descriptions are provided in Supplementary Table S2.

**Table 2.** Top descriptors showing the largest absolute Pearson correlations (*R*) with experimental *pHC*_50_ across different descriptor categories.

| Pfeature | ***R*** | Mordred | ***R*** | RDkit | ***R*** | Structural | ***R*** |
|---|---|---|---|---|---|---|---|
| PCP_NE_pH | 0.251 | PEOE_VSA6 | 0.345 | PEOE_VSA6 | 0.339 | nonpolar_sasa | 0.313 |
| PCP_NE | 0.251 | Xc-3dv | 0.315 | SlogP_VSA3 | 0.260 | nonpolar_residues | 0.301 |
| TPC_NVK | 0.241 | Xpc-5dv | 0.299 | Chi2n | 0.254 | nonpolar_fraction | 0.229 |
| TPC_IDG | 0.202 | Xpc-4dv | 0.294 | EState_VSA6 | 0.254 | hydrophobicity_mean_Eisenberg | 0.202 |
| TPC_DGA | 0.200 | Xpc-6dv | 0.292 | Chi2v | 0.253 | sequence_mw_kda | 0.201 |
| DPC1_KK | -0.192 | ATSC3v | −0.249 | BCUT2D_LOGPLOW | −0.148 | contact_order_15.0A | −0.161 |
| AAC_K | -0.212 | SsssCH | −0.250 | VSA_EState7 | −0.161 | avg_isoelectric_point | −0.166 |
| PCP_HL | -0.260 | ATSC7pe | −0.260 | MinEStateIndex | −0.173 | freq_LYS | −0.169 |
| PCP_PC | -0.263 | ATSC7are | −0.264 | HallKierAlpha | −0.225 | charge_density | −0.172 |
| PCP_BS | -0.263 | ATSC7se | −0.265 | VSA_EState5 | −0.243 | charged_fraction | −0.172 |

### 3.3 Molecular representation benchmarking on the Benchmarking Dataset

The Benchmarking Dataset (n = 1,100), comprising the structure-available subset of the curated peptide collection, was used for systematic comparison of molecular representations for quantitative *pHC*_50_ prediction. The same peptides were represented using sequence/composition-based, chemical-derived, protein and chemical language models, and PDB-derived structural features, enabling a controlled comparison of their predictive performance. Models were evaluated using five-fold cross-validation and an independent validation set.

#### 3.3.1 Sequence/composition-based ML models

A diverse set of machine learning regression algorithms was evaluated using individual sequence-based feature representations. Overall, ensemble tree-based methods consistently outperformed the remaining regression algorithms across all descriptor sets, with ET and RF producing the best results. Among the evaluated descriptors, DPC achieved the highest predictive performance using the Bagging regressor, yielding a *R* of 0.556 and an *R*^2^ of 0.281 on the independent set. PCP was the second-best representation, with RF achieving *R* = 0.515 and *R*^2^ = 0.26, followed by amino acid composition (AAC) (*R* = 0.491, *R*^2^ = 0.204) and tripeptide composition (TPC) (*R* = 0.425, *R*^2^ = 0.16). Subsequently, adding the modification-flags substantially improved performance. For AAC with ET, the independent set *R* increased from 0.491 to 0.593 and *R*^2^ from 0.204 to 0.345. Similar gains were seen for the other composition feature sets (Table 3).

**Table 3.**
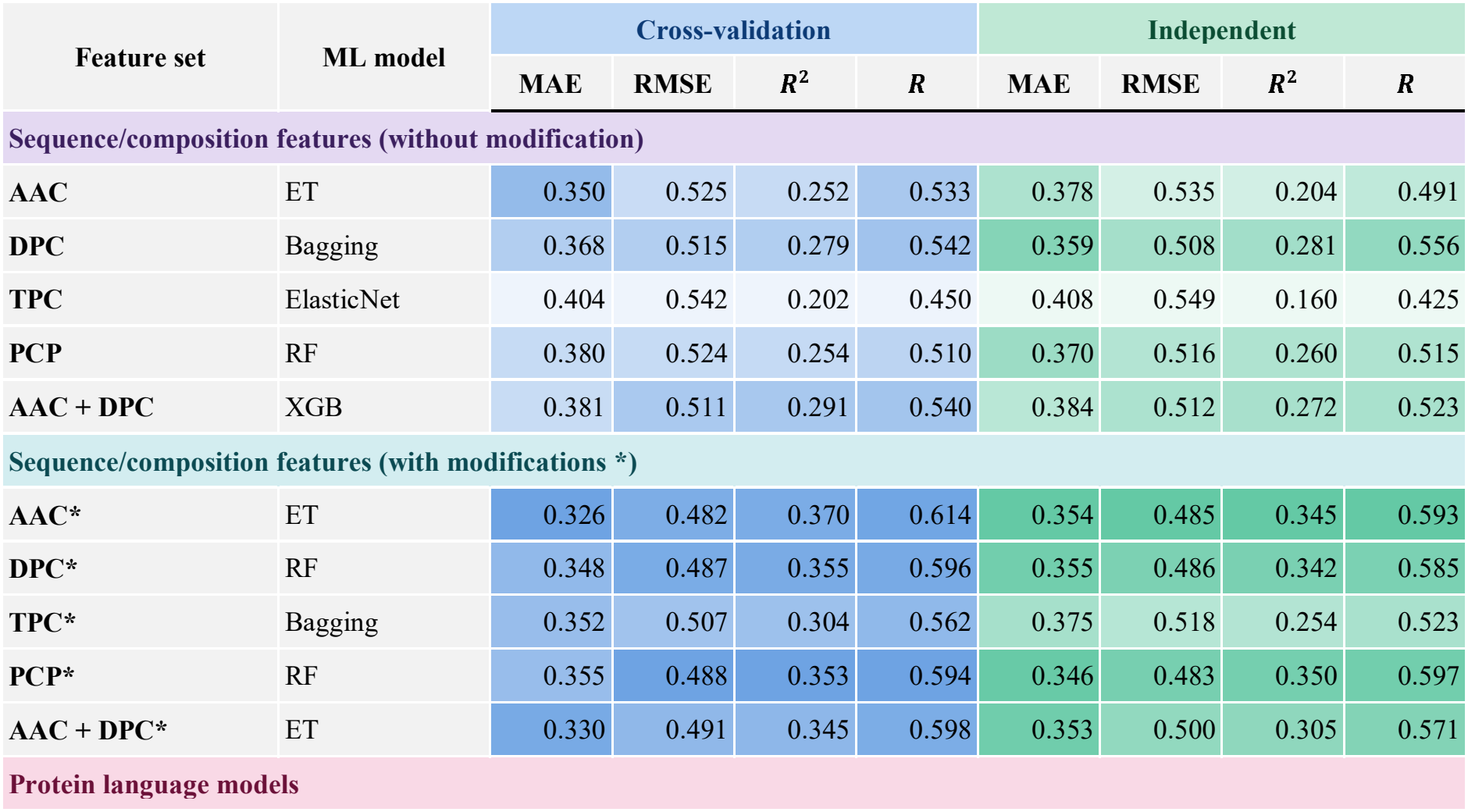
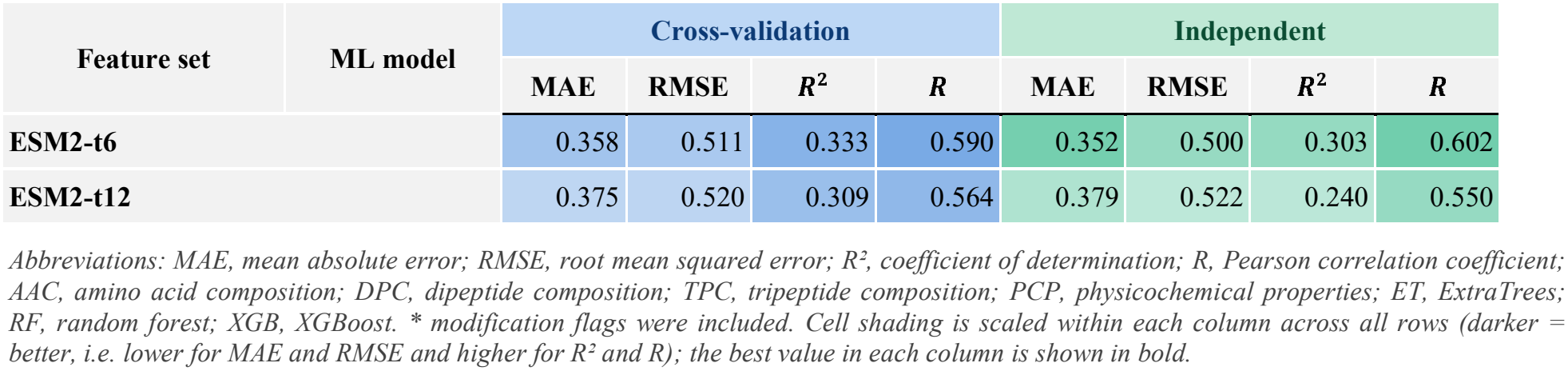
Performance comparison of the best-performing sequence/composition-based models (with and without modification flags) and protein language models for predicting peptide hemolytic activity on the benchmarking dataset.

| **Feature set** | **ML model** | **Cross-validation** |  |  |  | **Independent** |  |  |  |
|  |  | **MAE** | **RMSE** | ***R*<sup>2</sup>** | ***R*** | **MAE** | **RMSE** | ***R*<sup>2</sup>** | ***R*** |
|---|---|---|---|---|---|---|---|---|---|
| **Sequence/composition features (without modification)** |  |  |  |  |  |  |  |  |  |
| **AAC** | ET | 0.350 | 0.525 | 0.252 | 0.533 | 0.378 | 0.535 | 0.204 | 0.491 |
| **DPC** | Bagging | 0.368 | 0.515 | 0.279 | 0.542 | 0.359 | 0.508 | 0.281 | 0.556 |
| **TPC** | ElasticNet | 0.404 | 0.542 | 0.202 | 0.450 | 0.408 | 0.549 | 0.160 | 0.425 |
| **PCP** | RF | 0.380 | 0.524 | 0.254 | 0.510 | 0.370 | 0.516 | 0.260 | 0.515 |
| **AAC + DPC** | XGB | 0.381 | 0.511 | 0.291 | 0.540 | 0.384 | 0.512 | 0.272 | 0.523 |
| **Sequence/composition features (with modifications \*)** |  |  |  |  |  |  |  |  |  |
| **AAC\*** | ET | 0.326 | 0.482 | 0.370 | 0.614 | 0.354 | 0.485 | 0.345 | 0.593 |
| **DPC\*** | RF | 0.348 | 0.487 | 0.355 | 0.596 | 0.355 | 0.486 | 0.342 | 0.585 |
| **TPC\*** | Bagging | 0.352 | 0.507 | 0.304 | 0.562 | 0.375 | 0.518 | 0.254 | 0.523 |
| **PCP\*** | RF | 0.355 | 0.488 | 0.353 | 0.594 | 0.346 | 0.483 | 0.350 | 0.597 |
| **AAC + DPC\*** | ET | 0.330 | 0.491 | 0.345 | 0.598 | 0.353 | 0.500 | 0.305 | 0.571 |
| **Protein language models** |  |  |  |  |  |  |  |  |  |
| **Feature set** | **ML model** | **Cross-validation** |  |  |  | **Independent** |  |  |  |
|  |  | **MAE** | **RMSE** | ***R*<sup>2</sup>** | ***R*** | **MAE** | **RMSE** | ***R*<sup>2</sup>** | ***R*** |
| **ESM2-t6** |  | 0.358 | 0.511 | 0.333 | 0.590 | 0.352 | 0.500 | 0.303 | 0.602 |
| **ESM2-t12** |  | 0.375 | 0.520 | 0.309 | 0.564 | 0.379 | 0.522 | 0.240 | 0.550 |

*Abbreviations: MAE, mean absolute error; RMSE, root mean squared error; R<sup>2</sup>, coefficient of determination; R, Pearson correlation coefficient; AAC, amino acid composition; DPC, dipeptide composition; TPC, tripeptide composition; PCP, physicochemical properties; ET, ExtraTrees; RF, random forest; XGB, XGBoost. \* modification flags were included. Cell shading is scaled within each column across all rows (darker = better, i.e. lower for MAE and RMSE and higher for R<sup>2</sup> and R); the best value in each column is shown in bold.*

#### 3.3.2 Protein language models

PLMs were evaluated directly as regression models using ESM2-t6 and ESM2-t12. The smaller ESM2-t6 model outperformed ESM2-t12, achieving an independent *R* of 0.602 and *R*^2^ of 0.303. On the Benchmarking Dataset, ESM2-t6 was comparable to the best composition-plus-flag models (*R* = 0.602 versus 0.597 for PCP*), whereas ESM2-t12 performed below all flag-based composition models except TPC* (*R* = 0.523) (Table 3). These results indicate that, for this dataset, compositional features combined with modification flags match or exceed pretrained protein language models while using far fewer features and requiring no pretraining.

#### 3.3.3 Chemical descriptor-based ML models

Regression models were developed using three classes of chemical descriptors: Morgan fingerprints, RDKit descriptors, and Mordred descriptors. Multiple regression algorithms were evaluated for each feature set, and tree-based ensemble methods delivered the best performance. RF emerged as the optimal model for Mordred descriptor sets, whereas ET performed best with RDKit descriptors. Among the evaluated representations, Mordred descriptors achieved the highest predictive performance. The RF model trained on Mordred descriptors produced a *R* of 0.619 and *R*^2^ = 0.379 during five-fold CV, and maintained strong generalization on the independent set with *R* = 0.639 and *R*^2^ = 0.397. The RDKit descriptor model performed comparably on the independent set (*R* = 0.630, *R*^2^ = 0.396), indicating slightly lower generalizability than the Mordred-based model. In contrast, the Morgan fingerprint representation yielded the lowest performance, with an independent *R* = 0.530 and *R*^2^ of 0.277, suggesting that binary fingerprint representations capture less quantitative information relevant to hemolytic activity than descriptor-based molecular representations. (Table 4)

**Table 4.** Performance of regression models for predicting peptide-based hemolytic activity on cross-validation and an independent dataset. Comparison of the best-performing chemical-based and chemical language models.

| **Feature set** | **Model** | **Cross-validation** |  |  |  | **Independent** |  |  |  |
|  |  | **MAE** | **RMSE** | ***R*<sup>2</sup>** | ***R*** | **MAE** | **RMSE** | ***R*<sup>2</sup>** | ***R*** |
|---|---|---|---|---|---|---|---|---|---|
| **Chemical-based descriptors and fingerprints** |  |  |  |  |  |  |  |  |  |
| **Mordred** | RF | 0.346 | **0.478** | **0.379** | **0.619** | 0.338 | **0.466** | **0.397** | **0.639** |
| **RDKit** | ET | **0.337** | 0.480 | 0.375 | 0.614 | **0.336** | **0.466** | 0.396 | 0.630 |
| **Morgan Fingerprint** | RF | 0.369 | 0.519 | 0.268 | 0.521 | 0.362 | 0.510 | 0.277 | 0.530 |
| **Chemical language models** |  |  |  |  |  |  |  |  |  |
| **ChemBERTa 77M MTR** |  | 0.392 | 0.521 | 0.256 | 0.511 | 0.407 | 0.582 | 0.065 | 0.346 |
| **ChemBERTa 100M** |  | 0.439 | 0.587 | 0.062 | 0.309 | 0.424 | 0.600 | 0.021 | 0.285 |
| **PubChemLLM 10M** |  | 0.460 | 0.588 | 0.060 | 0.321 | 0.415 | 0.570 | 0.093 | 0.307 |
| **BindingDB SMILES BERT** |  | 0.451 | 0.598 | 0.028 | 0.193 | 0.428 | 0.610 | 0.035 | 0.094 |

*Abbreviations: MAE, mean absolute error; RMSE, root mean squared error; R², coefficient of determination; R, Pearson correlation coefficient. Cell shading is scaled within each column across all rows (darker = better, i.e. lower for MAE and RMSE and higher for R² and R); the best value in each column is shown in bold.*

#### 3.3.4 Chemical language models

CLMs were also evaluated as end-to-end regression models. Among these, ChemBERTa-77M-MTR achieved *R* = 0.346 and *R*^2^ of 0.065 on the independent set, followed by PubChemLLM 10M (*R* = 0.307, *R*^2^ = 0.093) and ChemBERTa 100M (*R* = 0.285, *R*^2^ = 0.021). Despite being pre-trained on large molecular databases, these transformer-based models were outperformed by conventional descriptor-based machine learning models, indicating that chemistry descriptors remain more effective than current pre-trained molecular language models for predicting the quantitative hemolytic activity of chemically modified peptides in the present dataset. The corresponding best-performing chemical-based models in Table 4.

#### 3.3.5 Structural descriptor-based ML model

Structures generated using PEPstrMOD2 were evaluated through two complementary representations. First, structural descriptors were extracted directly from the PDB models. Second, the PDB-derived structures were converted into chemical SMILES, from which Mordred descriptors, RDKit descriptors, and Morgan fingerprints were calculated. Multiple machine-learning models were evaluated for each representation, and their predictive performance was compared using cross-validation and an independent set.

For the PDB-derived structural descriptors, 208 features were extracted from the predicted structures and used to develop the model. Tree-based ensemble methods showed the strongest performance, with ET providing the best results, achieving a cross-validation *R* of 0.589 and *R*^2^ of 0.344, and an independent *R* of 0.561 and *R*^2^ of 0.313 (Table 5).

**Table 5.** Performance of chemical descriptor-based and language models for predicting peptide hemolytic activity.

| **Feature set** | **Model** | **Cross-validation** |  |  |  | **Independent** |  |  |  |
|  |  | **MAE** | **RMSE** | ***R*<sup>2</sup>** | ***R*** | **MAE** | **RMSE** | ***R*<sup>2</sup>** | ***R*** |
|---|---|---|---|---|---|---|---|---|---|
| **Structure-based descriptors and fingerprints** |  |  |  |  |  |  |  |  |  |
| **Structural descriptors** | ET | 0.356 | 0.507 | 0.344 | 0.589 | 0.365 | 0.497 | 0.313 | 0.561 |
| **Mordred** | ET | **0.337** | **0.466** | **0.410** | **0.641** | **0.325** | **0.454** | **0.426** | **0.654** |
| **RDKit** | RF | 0.347 | 0.474 | 0.389 | 0.628 | 0.348 | 0.472 | 0.380 | 0.624 |
| **Morgan Fingerprint** | NuSVR | 0.385 | 0.538 | 0.216 | 0.471 | 0.377 | 0.531 | 0.214 | 0.480 |
| **Chemical language models** |  |  |  |  |  |  |  |  |  |
| **ChemBERTa 77M MTR** |  | 0.391 | 0.520 | 0.260 | 0.515 | 0.394 | 0.550 | 0.163 | 0.447 |
| **ChemBERTa 100M** |  | 0.461 | 0.603 | 0.013 | 0.346 | 0.425 | 0.595 | 0.013 | 0.390 |
| **PubChemLLM 10M** |  | 0.427 | 0.572 | 0.109 | 0.395 | 0.419 | 0.585 | 0.047 | 0.357 |
| **BindingDB SMILES BERT** |  | 0.474 | 0.646 | -0.135 | 0.303 | 0.485 | 0.672 | 0.017 | 0.279 |

*Abbreviations: MAE, mean absolute error; RMSE, root mean squared error; R<sup>2</sup>, coefficient of determination; R, Pearson correlation coefficient. Cell shading is scaled within each column across all rows (darker = better, i.e. lower for MAE and RMSE and higher for R<sup>2</sup> and R); the best value in each column is shown in bold.*

The PDB models were subsequently converted to SMILES to generate chemical representations. Among these, the PDB-derived SMILES Mordred descriptors provided the strongest predictive performance, with ET achieving an *R* of 0.641 and *R*^2^ of 0.410 in five-fold cross-validation and maintaining comparable performance on the independent set *R* = 0.654, *R*^2^ = 0.426). RDKit descriptors showed slightly lower performance, with *R* = 0.628 and *R*^2^ = 0.389 during cross-validation, and *R* = 0.624 and *R*^2^ = 0.380 on the independent set. In contrast, Morgan fingerprints showed the lowest predictive performance (*R* = 0.480, *R*^2^ = 0.214, on the independent set). Overall, these results indicate that PDB-derived SMILES Mordred descriptors captured the most informative quantitative structural and chemical characteristics among the evaluated representations (Table 5).

CLMs were also evaluated using the PDB-derived SMILES representations. Among the evaluated models, ChemBERTa 77M MTR achieved the best performance on the independent set (*R* = 0.447, *R*^2^ = 0.163), followed by ChemBERTa 100M (*R* = 0.390, *R*^2^ = 0.013) and PubChemLLM 10M (*R* = 0.357, *R*^2^ = 0.047). Although the CLM-based models showed lower predictive performance than the descriptor-based representations derived from structure-generated descriptors, their performance was higher than that obtained from the corresponding chemical representations. This suggests that the structural information encoded in the PDB-derived SMILES may provide additional molecular context for chemical language-model representations. A comparison of the best-performing models across all evaluated representations is provided in Supplementary Table S3.1.

#### 3.3.6 Feature Selection

To develop compact yet accurate regression models, feature selection was performed on the best-performing Mordred descriptors derived from chemical and structural SMILES. Multiple feature-selection strategies were evaluated in combination with different regression algorithms. Across the SMILES-derived feature sets, tree-based ensemble regressors consistently showed the best performance (Supplementary Table S3.1). Different numbers of selected descriptors were subsequently evaluated to identify an appropriate balance between predictive performance and feature dimensionality.

For the structural Mordred descriptors, the ET regressor (ETR-100) combined with permutation-based feature selection achieved the best performance using 100 selected features, with *R* = 0.643 and *R*^2^ = 0.413 in five-fold cross-validation and *R* = 0.653 and *R*^2^ = 0.424 on the independent set (Table 6A). This performance was comparable to that of the corresponding baseline model using the complete descriptor set (*R* = 0.654, *R*^2^ = 0.426; Table 5), indicating that most of the predictive information was retained in a substantially smaller feature subset.

**Table 6.** Feature selection using Mordred descriptors for predicting peptide hemolytic activity: (A) PDB-derived Mordred descriptors selected using ET permutation importance and (B) chemical descriptors selected using XGB with Gini feature importance. Performance is evaluated for the top 100–500 features on cross-validation and an independent dataset.

| **Feature count** | **Cross-validation** |  |  |  | **Independent** |  |  |  |
|  | **MAE** | **RMSE** | ***R*<sup>2</sup>** | ***R*** | **MAE** | **RMSE** | ***R*<sup>2</sup>** | ***R*** |
|---|---|---|---|---|---|---|---|---|
| **A. Structural Mordred descriptors: ET with permutation-based feature selection** |  |  |  |  |  |  |  |  |
| **100** | 0.334 | 0.465 | 0.413 | 0.643 | 0.330 | **0.455** | **0.424** | **0.653** |
| **Feature count** | **Cross-validation** |  |  |  | **Independent** |  |  |  |
|  | **MAE** | **RMSE** | ***R*<sup>2</sup>** | ***R*** | **MAE** | **RMSE** | ***R*<sup>2</sup>** | ***R*** |
| **150** | 0.338 | 0.470 | 0.400 | 0.633 | 0.331 | 0.464 | 0.401 | 0.635 |
| **200** | **0.332** | 0.462 | 0.421 | 0.649 | 0.328 | 0.463 | 0.404 | 0.637 |
| **300** | **0.332** | 0.462 | 0.421 | 0.650 | 0.328 | 0.464 | 0.402 | 0.635 |
| **400** | 0.334 | 0.465 | 0.414 | 0.644 | **0.325** | 0.456 | 0.421 | 0.650 |
| **500** | 0.333 | **0.461** | **0.423** | **0.651** | 0.326 | 0.457 | 0.419 | 0.649 |
| **B. Chemical descriptors: XGB with Gini importance-based feature selection** |  |  |  |  |  |  |  |  |
| **100** | 0.334 | 0.471 | 0.399 | 0.634 | 0.335 | 0.460 | 0.410 | 0.645 |
| **150** | 0.333 | 0.470 | 0.399 | 0.633 | 0.330 | 0.462 | 0.407 | 0.641 |
| **200** | 0.332 | 0.468 | 0.404 | 0.637 | 0.349 | 0.485 | 0.347 | 0.596 |
| **300** | 0.334 | 0.472 | 0.395 | 0.630 | 0.332 | 0.465 | 0.399 | 0.633 |
| **400** | 0.336 | 0.476 | 0.384 | 0.621 | 0.335 | 0.463 | 0.404 | 0.639 |
| **500** | 0.336 | 0.478 | 0.381 | 0.619 | 0.338 | 0.469 | 0.388 | 0.627 |

*Abbreviations: MAE, mean absolute error; RMSE, root mean squared error; R<sup>2</sup>, coefficient of determination; R, Pearson correlation coefficient. Cell shading is scaled within each column across both panels (darker = better, i.e. lower for MAE and RMSE and higher for R<sup>2</sup> and R); the best value in each column is shown in bold.*

For the chemical Mordred descriptors, XGB combined with Gini-importance-based feature selection achieved the best cross-validation performance using 100 selected features (*R* = 0.634, *R*^2^ = 0.399), with slightly improved performance on the independent set (*R* = 0.645, *R*^2^ = 0.410). Increasing the feature subset beyond 200 descriptors did not provide a meaningful improvement, further indicating that a relatively small number of molecular descriptors captured most of the predictive information. The complete feature-selection results and performance across different feature-subset sizes are provided in Table 6B.

### 3.4 Comparative evaluation on the expanded dataset

To enable a full comparison of different molecular representations for quantitative prediction, the best-performing chemistry-based (Mordred), composition-based (Pfeature) were re-evaluated on the expanded dataset comprising 1924 chemically modified peptides. In addition, the reduced sequence descriptor sets (AAC and AAC+DPC) and PLM were included to assess the relative predictive capability of conventional sequence descriptors, learned sequence representations, molecular descriptors, and structural features under identical experimental conditions. Multiple machine learning regression algorithms were evaluated for each feature representation, and the best-performing model was selected based on CV performance.

#### 3.4.1 Sequence/Composition-based models

A diverse set of machine learning regression algorithms was evaluated using individual composition-based feature representations. Among the evaluated descriptors, AAC + DPC achieved the highest predictive performance using the RF regressor, yielding a *R* of 0.526 and an *R*^2^ of 0.274 on the independent set. Physicochemical properties (PCP) was the second-best representation, with RF achieving *R* = 0.496 and *R*^2^ = 0.245, followed by di-peptide composition (DPC) (*R* = 0.479, *R*^2^ = 0.225) and amino acid composition (AAC) (*R* = 0.477, *R*^2^ = 0.218) (Table 7). We observed the same trend on the Expanded Dataset. Adding the modification-context vector improved performance for all composition-based feature sets. The best model, AAC improved from *R* = 0.477 and *R*^2^ = 0.218 (NuSVR) without modifications to *R* = 0.602 and *R*^2^ = 0.362 (AAC*) with modifications on the independent set. The PLMs (ESM2-t6 and ESM2-t12) performed worse than the composition combined with modification-flag models (independent *R* = 0.500 and 0.526, respectively).

**Table 7.** Performance comparison of the best-performing sequence/composition-based models (with and without modification flags) and protein language models for predicting peptide hemolytic activity on the expanded dataset.

| **Feature set** | **ML model** | **Cross-validation** |  |  |  | **Independent** |  |  |  |
|  |  | **MAE** | **RMSE** | ***R*<sup>2</sup>** | ***R*** | **MAE** | **RMSE** | ***R*<sup>2</sup>** | ***R*** |
|---|---|---|---|---|---|---|---|---|---|
| **Pfeature sequence/composition features (without modification)** |  |  |  |  |  |  |  |  |  |
| **AAC** | NuSVR | 0.402 | 0.561 | 0.262 | 0.515 | 0.404 | 0.567 | 0.218 | 0.477 |
| **DPC** | NuSVR | 0.394 | 0.547 | 0.300 | 0.550 | 0.410 | 0.565 | 0.225 | 0.479 |
| **TPC** | NuSVR | 0.402 | 0.559 | 0.269 | 0.522 | 0.407 | 0.566 | 0.221 | 0.473 |
| **PCP** | RF | 0.386 | 0.531 | 0.338 | 0.585 | 0.409 | 0.558 | 0.245 | 0.496 |
| **AAC + DPC** | RF | 0.378 | 0.531 | 0.339 | 0.587 | 0.401 | 0.547 | 0.274 | 0.526 |
| **Pfeature sequence/composition features (with modifications, \*)** |  |  |  |  |  |  |  |  |  |
| **AAC\*** | ET | **0.342** | **0.482** | **0.455** | **0.679** | **0.365** | **0.513** | **0.362** | **0.602** |
| **DPC\*** | RF | 0.369 | 0.510 | 0.390 | 0.626 | 0.380 | 0.516 | 0.352 | 0.594 |
| **TPC\*** | RF | 0.357 | 0.497 | 0.421 | 0.649 | 0.365 | 0.514 | 0.358 | 0.601 |
| **PCP\*** | RF | 0.363 | 0.501 | 0.411 | 0.641 | 0.377 | 0.519 | 0.345 | 0.591 |
| **AAC + DPC\*** | RF | 0.364 | 0.507 | 0.397 | 0.631 | 0.382 | 0.515 | 0.355 | 0.599 |
| **Protein language models** |  |  |  |  |  |  |  |  |  |
| **ESM2-t6** |  | 0.395 | 0.525 | 0.277 | 0.557 | 0.404 | 0.544 | 0.223 | 0.500 |
| **ESM2-t12** |  | 0.375 | 0.498 | 0.387 | 0.634 | 0.420 | 0.549 | 0.254 | 0.526 |

*Abbreviations: MAE, mean absolute error; RMSE, root mean squared error; R², coefficient of determination; R, Pearson correlation coefficient; AAC, amino acid composition; DPC, dipeptide composition; TPC, tripeptide composition; PCP, physicochemical properties. \* indicates modification flags were included. Cell shading is scaled within each column across all rows (darker = better, i.e. lower for MAE and RMSE and higher for R² and R)*

#### 3.4.2 Chemical descriptor-based ML models

Chemical representations were evaluated on a different set of descriptors, mainly Mordred, RDKit, and Morgan Fingerprint descriptor models. RF achieved comparable predictive performance on Mordred descriptor set in the expanded data set (*R* = 0.603, *R*^2^ = 0.353) and, with RDKit independent data score performed fairly well (*R* = 0.600, *R*^2^ = 0.358), demonstrating that both chemistry-aware and advanced composition-based (modification-aware) descriptors provide strong predictive capability for estimating hemolytic activity in chemically modified peptides. The Morgan fingerprint performed the worst among ML models, with NuSVR scoring *R* of 0.457 and *R*^2^ of 0.2. Subsequently, CLM were also used, and ChemBERTa 77M MTR outperformed all the other CLM with (*R* = 0.477, *R*^2^ = 0.214), followed by ChemBERTa 100M (*R* = 0.377, *R*^2^ = 0.137) and PubChemLLM 10M (*R* = 0.362, *R*^2^ = 0.127) (Table 8). Mordred and RDKit descriptors performed equivalently, and Mordred was carried forward for feature selection and deployment.

**Table 8.** Performance comparison of the best-performing chemical descriptor-based and chemical language models for predicting peptide hemolytic activity on the expanded dataset, evaluated on expanded dataset.

| **Feature set** | **Model** | **Cross-validation** |  |  |  | **Independent** |  |  |  |
|  |  | **MAE** | **RMSE** | ***R*<sup>2</sup>** | ***R*** | **MAE** | **RMSE** | ***R*<sup>2</sup>** | ***R*** |
|---|---|---|---|---|---|---|---|---|---|
| **MAP SMILES-based descriptors and fingerprints** |  |  |  |  |  |  |  |  |  |
| **Mordred** | RF | 0.367 | 0.506 | 0.399 | 0.632 | **0.378** | **0.516** | **0.353** | **0.603** |
| **RDKit** | RF | **0.362** | **0.502** | **0.410** | **0.641** | 0.381 | 0.514 | 0.358 | 0.600 |
| **Morgan Fingerprint** | NuSVR | 0.409 | 0.570 | 0.239 | 0.495 | 0.411 | 0.574 | 0.200 | 0.457 |
| **Chemical language models** |  |  |  |  |  |  |  |  |  |
| **ChemBERTa 77M MTR** |  | 0.398 | 0.543 | 0.297 | 0.549 | 0.412 | 0.570 | 0.214 | 0.477 |
| **ChemBERTa 100M** |  | 0.468 | 0.618 | 0.103 | 0.351 | 0.446 | 0.596 | 0.137 | 0.377 |
| **PubChemLLM 10M** |  | 0.462 | 0.608 | 0.132 | 0.388 | 0.452 | 0.599 | 0.127 | 0.362 |
| **BindingDB SMILES BERT** |  | 0.489 | 0.656 | 0.009 | 0.192 | 0.471 | 0.643 | 0.005 | 0.263 |

*Abbreviations: MAE, mean absolute error; RMSE, root mean squared error; R<sup>2</sup>, coefficient of determination; R, Pearson correlation coefficient. Cell shading is scaled within each column across all rows (darker = better, i.e. lower for MAE and RMSE and higher for R<sup>2</sup> and R)*

#### 3.4.3 Feature Selection

Mordred descriptors consistently ranked among the strongest-performing molecular representations and yielded the best-selected deployment models. To develop compact yet accurate regression models, feature selection was performed on Mordred molecular descriptors over an expanded dataset. Multiple feature selection methods were evaluated in combination with a diverse panel of regression algorithms. Across the SMILES sets, the tree-based regressor achieved the best performance (Supplementary Table S3.2). Different feature subset sizes were subsequently investigated to identify the optimal balance between predictive accuracy and model complexity. In chemical-based models, XGBoost with Permutation based feature selection on Mordred descriptors gave the best result at 100 features with a cross-validation score of *R* 0.668 and *R*^2^ 0.445 (Table 9), whereas in independent score slightly increased to *R* = 0.625 and *R*^2^ = 0.390 from the baseline model (Table 8). The 100-feature model was selected because increasing the subset beyond 100 features did not yield a significant improvement in CV performance.

**Table 9.** Feature selection using Mordred chemical descriptors with an XGB model and permutation importance on the expanded dataset, evaluated for the top 50–500 features.

| **Feature count** | **Cross-validation** |  |  |  | **Independent** |  |  |  |
|  | **MAE** | **RMSE** | ***R*<sup>2</sup>** | ***R*** | **MAE** | **RMSE** | ***R*<sup>2</sup>** | ***R*** |
|---|---|---|---|---|---|---|---|---|
| **50** | 0.363 | 0.499 | 0.417 | 0.647 | 0.389 | 0.531 | 0.315 | 0.565 |
| **70** | 0.361 | 0.500 | 0.414 | 0.644 | 0.378 | 0.517 | 0.352 | 0.594 |
| **100** | **0.356** | **0.487** | **0.445** | **0.668** | 0.365 | **0.501** | **0.390** | **0.625** |
| **150** | 0.356 | 0.494 | 0.427 | 0.655 | 0.369 | 0.508 | 0.374 | 0.612 |
| **200** | 0.353 | 0.492 | 0.432 | 0.659 | **0.363** | 0.504 | 0.383 | 0.619 |
| **300** | 0.357 | 0.497 | 0.422 | 0.652 | 0.376 | 0.515 | 0.356 | 0.597 |
| **400** | 0.358 | 0.499 | 0.418 | 0.648 | 0.371 | 0.514 | 0.359 | 0.600 |
| **500** | 0.362 | 0.504 | 0.405 | 0.639 | 0.376 | 0.514 | 0.360 | 0.600 |

*Abbreviations: MAE, mean absolute error; RMSE, root mean squared error; R<sup>2</sup>, coefficient of determination; R, Pearson correlation coefficient. Cell shading is scaled within each column across all rows (darker = better, i.e. lower for MAE and RMSE and higher for R<sup>2</sup> and R)*

### 3.5 Final models selected for deployment

To develop computationally efficient yet accurate predictive models for deployment, the best-performing feature-selected models from the regression analyses were selected by jointly considering predictive performance, feature dimensionality, and computational cost. Rather than choosing models solely on marginal improvements in predictive value, preference was given to models that achieved comparable performance with fewer features, thereby reducing execution time and improving scalability for high-throughput peptide screening.

#### 3.5.1 Model deployment

Best models were selected for deployment. The primary chemical model (XGB-100, Expanded Dataset) is an XGBoost regressor trained on the Expanded Dataset (n = 1,924) using 100 Mordred descriptors selected by permutation-based feature selection, calculated from SMILES generated directly from MAP-annotated sequences. It achieved an independent *R* of 0.625 and *R*^2^ of 0.390 (Table 9) and requires no three-dimensional structure. The full list of 100 Mordred descriptors is provided in Supplementary Table S4. A second sequence model (ET-AAC*, Expanded Dataset) was also selected for deployment and achieved an independent *R* of 0.602 and *R*^2^ of 0.362. ETR-100 was deployed as a structure-dependent model. Third, the structure model (ETR-100, Benchmark Dataset) was trained on the Benchmarking Dataset (n = 1,100) using 100 Mordred descriptors selected by permutation importance, calculated from chemical SMILES derived from PEPstrMOD2-generated PDB structures. Structure model achieved *R* 0.653 and *R*^2^ 0.424 on an independent dataset (Table 6A). Because it requires a PEPstrMOD2 structure, it is applicable only to peptides carrying modifications supported by PEPstrMOD2. All three models (sequence, chemical, and structure) are deployed on a web server and standalone.

To evaluate practical applicability, runtime was assessed on datasets of 100 and 1,000 peptides using an AMD EPYC 128-core server with 100GB of RAM. XGB-100 processed 1,000 peptides in 15 minutes and 100 peptides in approximately 1 minute. Meanwhile running sequence based, ET model processed 1,000 peptides in 24 seconds and 100 peptides in 0.93 seconds. For ETR-100, the runtime was 9 minutes for 1000 peptides and 1 minute for 100 peptides.

### 3.6 Benchmarking

To contextualize the predictive performance of HemoPImod2, we benchmarked our models first against HemoPI-MOD^62^ [32153395] the only existing predictor built specifically for chemically modified peptides and subsequently against HemoPI2^52^ on our independent test sets (Table 10). Other recent predictors such as HemPepPred^61^ were excluded because their implementation restricts inputs to short, unmodified sequences (model does not support peptides longer than 6 residues or those containing non-natural amino acids). HemoPI-MOD is a 3D structure-based binary classifier operating at the 100 *μM* threshold, predictions were generated from PEPstrMOD2-modeled PDB structures across the non-overlapping structure-available independent set (*n* = 195), with continuous HemoPImod2 predictions binarized at the same 100*μM* cutoff. At this threshold, HemoPI-MOD performed near-random (AUROC = 0.517, accuracy = 47.2%), whereas HemoPI2 achieved AUROC = 0.755–0.790 and accuracy = 69.6–72.3, whereas all three deployed HemoPImod2 models achieved substantially stronger discrimination: structure model reached AUROC = 0.790 and accuracy = 72.3%, while the sequence and chemical models achieved AUROC = 0.760 and 0.755, respectively accuracy = 69.6 (Table 10A).

**Table 10A.**
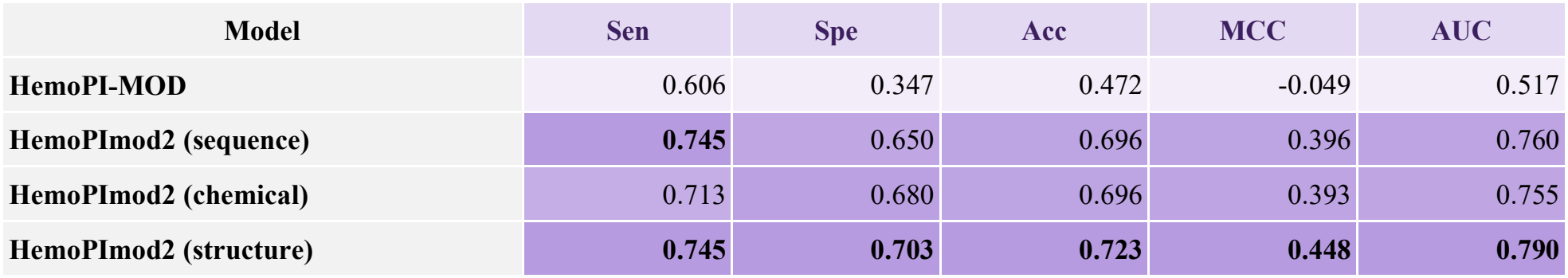
Binary Classification Benchmarking with HemoPI-MOD on HemoPImod2 Structure-Available Independent Set.

| **Model** | **Sen** | **Spe** | **Acc** | **MCC** | **AUC** |
|---|---|---|---|---|---|
| **HemoPI-MOD** | 0.606 | 0.347 | 0.472 | -0.049 | 0.517 |
| **HemoPImod2 (sequence)** | **0.745** | 0.650 | 0.696 | 0.396 | 0.760 |
| **HemoPImod2 (chemical)** | 0.713 | 0.680 | 0.696 | 0.393 | 0.755 |
| **HemoPImod2 (structure)** | **0.745** | **0.703** | **0.723** | **0.448** | **0.790** |

**Table 10B.**
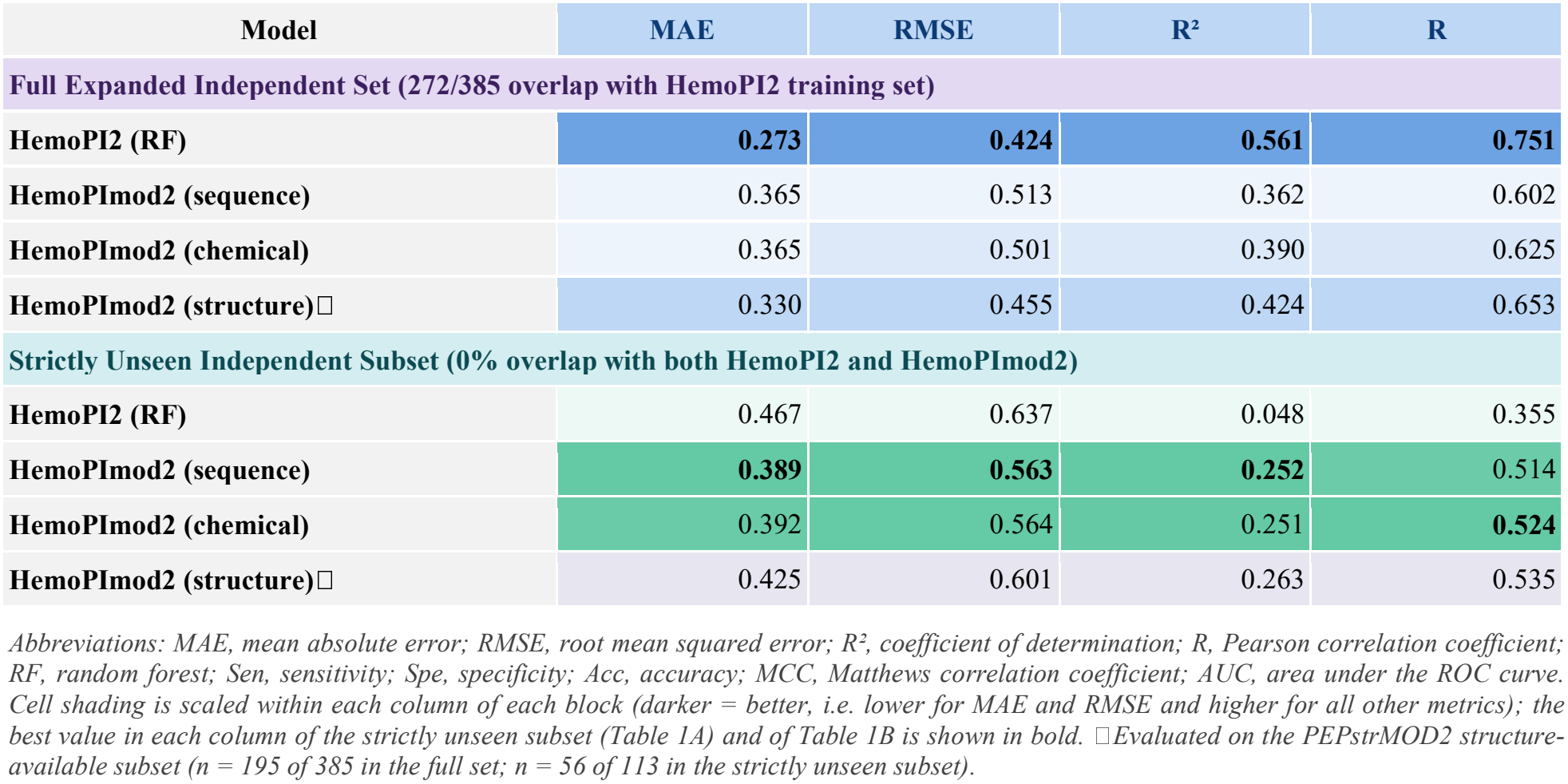
Quantitative Regression Benchmarking with HemoPI2 on HemoPImod2 Independent Set.

We next compared HemoPImod2 with HemoPI2, a sequence-based regression framework trained exclusively on canonical L-amino acid sequences. Because HemoPI2 ignores chemical modifications and treats modified analogs as unmodified canonical sequences only, peptides in the Expanded independent set (*n* = 385) were reduced to their canonical sequences prior to submission. On this full independent set, HemoPI2 (RF) yielded an apparent *R* = 0.751 (*R*^2^ = 0.561); however, 272 of these 385 peptides (70.6%) overlapped with HemoPI2’s training set because HemoPI2 ignores chemical modifications and treats modified analogs as canonical sequences only. When evaluated on the 113 peptides strictly unseen by both frameworks, HemoPI2’s performance dropped sharply to *R* = 0.355 (*R*^2^ = 0.048) whereas all three deployed HemoPImod2 models maintained substantially stronger generalization: sequence model achieved *R* = 0.514 (*R*^2^ = 0.252), chemical model achieved *R* = 0.524 (*R*^2^ = 0.251), and structure model reached *R* = 0.535 (*R*^2^ = 0.263) on the structure-available subset (*n* =56) (Table 10B). Together, these comparisons confirm the advantage of explicit modification modeling over both legacy structure-based classifiers and sequence-only regression tools.

### 3.7 Feature importance analysis

To identify the descriptors driving model predictions, feature importance was investigated for the best-performing chemical model (XGB-100). Descriptor importance was examined using SHapley Additive exPlanations (SHAP)^82^. Analysis was performed to quantify the contribution of individual descriptors to model predictions and to interpret both global and local model behaviour.

To characterize how individual descriptors shape predictions across the dataset, SHAP values were computed and summarized as a beeswarm plot for the top 20 descriptors ranked by mean absolute SHAP value (Figure 3A). PEOE_VSA6 and ATSC3v were the two most influential descriptors, and the two importance measures agree on this pair, as they also occupy the leading positions of the permutation-importance ranking used for feature selection (Supplementary Table S4). The two act in opposite directions: peptides with high PEOE_VSA6 values (red) were pushed toward higher predicted *pHC*_50_, indicating greater hemolytic potency, whereas high ATSC3v values were associated with negative SHAP contributions. Both reproduce the signs of the corresponding *R* reported in Section 3.2. Charge- and surface-related descriptors featured prominently among the remainder: RNCG (*q_min_*/∑*q_i_*), the relative negative charge, also ranked among the top contributors, with lower values associated with positive SHAP contributions (higher predicted *pHC*_50_). Rather than reflecting net molecular charge directly, lower RNCG indicates that negative partial charge is more evenly distributed across atomsas commonly seen in larger peptides or sequences lacking a single highly localized anionic center suggesting that partial-charge distribution and molecular size jointly influence model predictions. The largest individual excursions were observed for AATS8p and GATS4d at low feature values, although these affected only a limited number of peptides. The relatively even spread of SHAP values across the top 20 descriptors, rather than dominance by one or two features, is consistent with the ablation results, in which predictive performance was tolerant to the removal of individually high-ranked descriptors.

**Figure 3.**
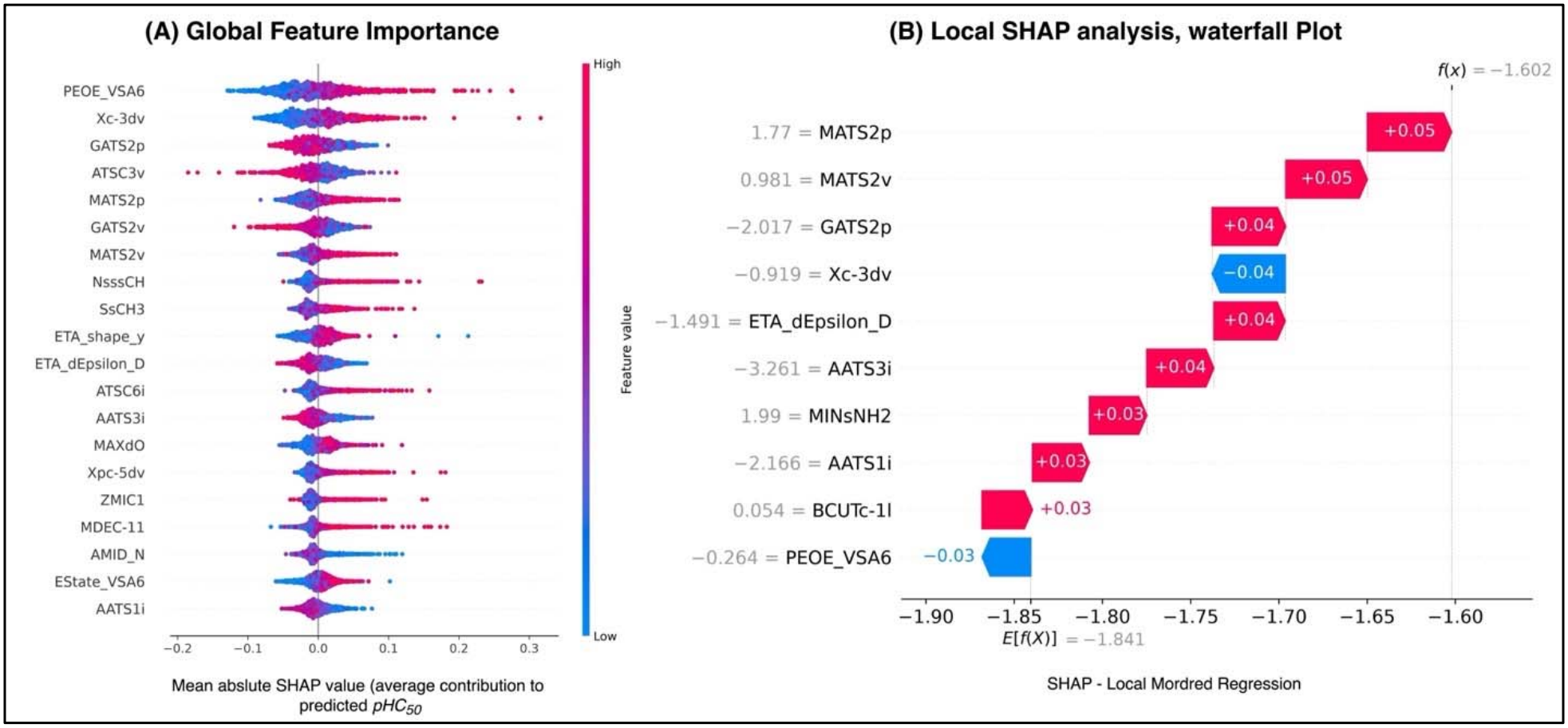
SHAP feature importance of the deployed XGB-100 model. A) Global SHAP summary showing the top 20 Mordred descriptors ranked by mean absolute SHAP value (red, high feature value; blue, low). B) Local SHAP waterfall plot for a representative peptide, showing the top 10 descriptors driving its prediction from the baseline E[f(X)] to the final predicted value f(x).

To illustrate how these global patterns translate into an individual prediction, a representative peptide from the independent set was selected for a local SHAP explanation (Figure 3B). The model’s baseline expectation across the dataset, E[f(X)] = −1.805, corresponding to an *HC*_50_ of approximately 64 μM, was shifted to a final predicted value of f(x) = −1.658 for this peptide, a net increase of about 0.15 in predicted *pHC*_50_, equivalent to a predicted *HC*_50_ of approximately 46 μM. Notably, the two globally most influential descriptors both acted against this shift, with ATSC3v contributing −0.10 and PEOE_VSA6 −0.08; in each case the direction is that expected from the global pattern, given the values these descriptors take for this peptide. The net positive shift instead arose from the accumulation of smaller positive contributions, led by AATSC0v (+0.06) and AMID_N (+0.05), followed by GATS2p, ETA_dEpsilon_D, and MAXdO (+0.04 each), and ATSC5i, AATS1i, and AATSC2p (+0.03 each), together with the remaining descriptors. This example shows that an individual prediction is not determined by the globally dominant descriptors alone: several moderate contributions can outweigh the two features with the largest average influence. The peptide-specific view therefore complements the global summary by showing how the same descriptor set combines differently across individual chemically modified peptides.

### 3.8 Ablation study

To evaluate the contributions of descriptor dimensionality and physicochemical categories to model performance, ablation analyses were conducted on the chemical model (XGB-100) pipeline using the Expanded Dataset (n = 1,924) with the same 80:20 training-independent test split (Supplementary Tables S5.1–S5.3). Three complementary strategies were employed: (i) sequential removal of the highest-ranked features, (ii) evaluation of individual descriptor categories, and (iii) cumulative addition of descriptor categories. The XGB-100 model showed substantial tolerance to the removal of highly ranked descriptors. Performance between 100 and 20 retained descriptors varied within a moderate range (declining from *R* = 0.625 at 100 features to 0.561 at 20 features) with no strictly monotonic trend, followed by a pronounced decline at 10 descriptors (Supplementary Table S5.1). Although 20 descriptors retained substantial predictive signal (*R* = 0.561$), all 100 descriptors were retained in the deployed XGB-100 model because they achieved peak five-fold cross-validation performance (*R* = 0.668, *R*^2^ = 0.445; Table 9) and the highest independent test accuracy (*R* = 0.625, *R*^2^ = 0.390), whereas computing 100 descriptors adds negligible overhead once SMILES are generated. When evaluated independently, electronic and charge-distribution descriptors (Set 1, 22 features) formed the strongest single category (*R* = 0.602, *R*^2^ = 0.362), followed by topology, shape, and connectivity (Set 4; *R* = 0.562, *R*^2^ = 0.312), atom-type and functional-group environment (Set 5; *R* = 0.511, *R*^2^ = 0.256), electronegativity and ionization (Set 2; *R* = 0.495, *R*^2^ = 0.221), and steric bulk, polarizability, and mass (Set 3; *R* = 0.489, *R*^2^ = 0.219) (Supplementary Table S5.2). Cumulative addition confirmed that while Set 1 alone captured the majority of the predictive variance (*R* = 0.602, *R*^2^ = 0.362), combining all five descriptor categories was required to recover the full XGB-100 performance (*R* = 0.625, *R*^2^ = 0.390; Supplementary Table S5.3).

### 3.9 Case study: evaluating engineered venom-derived peptides

To evaluate the practical utility of HemoPImod2 in real-world peptide optimization, we conducted a case study of 34 paired native and engineered venom-derived peptides curated from the literature (Supplementary Table S6)^33,83–105^. Natural venom toxins such as melittin, mastoparan, and crotalicidin (Table 1) possess potent antimicrobial and anticancer activities but suffer from dose-limiting hemolytic toxicity. The curated benchmark spans evolutionarily diverse venom sources (scorpions, spiders, honeybees, wasps, pit vipers, cobras, and marine fish) and captures major rational de-hemolysis strategies, including N– and C-terminal truncation, hydrophilic-face lysine substitution, flexible hinge insertion, chimerization, D-amino acid, and terminal amidation. Crucially, all 28 engineered analogs were strictly unseen during model training; five pairs shared a native parent scaffold present in the Expanded Dataset (UyCT1*, LyeTx I*, and Cupiennin 1a*; five pairs total), reflecting the common design scenario of optimizing a previously characterized toxin.

Predictions generated using the sequence model (ET-AAC*) achieved 100% directional agreement with experimental engineering outcomes (28/28 pairs; Figure 4a), with 100% directional concordance independently confirmed by the chemical model (XGB-100) (Supplementary Table S6). Across the cohort, rational modification shifted the median predicted *HC*_50_ from 27.5*μM* (IQR: 19.77 – 68.2*μM*) for native toxins to 115.8*μM* (IQR: 86.25 – 144.58*μM*) for engineered analogs (two-sided paired Wilcoxon signed-rank test, *P* = 7.45 × 10^-9^; Figure 4b), representing a median fold improvement of 3.10× (IQR: 2.00 – 5.72×).

**Figure 4.**
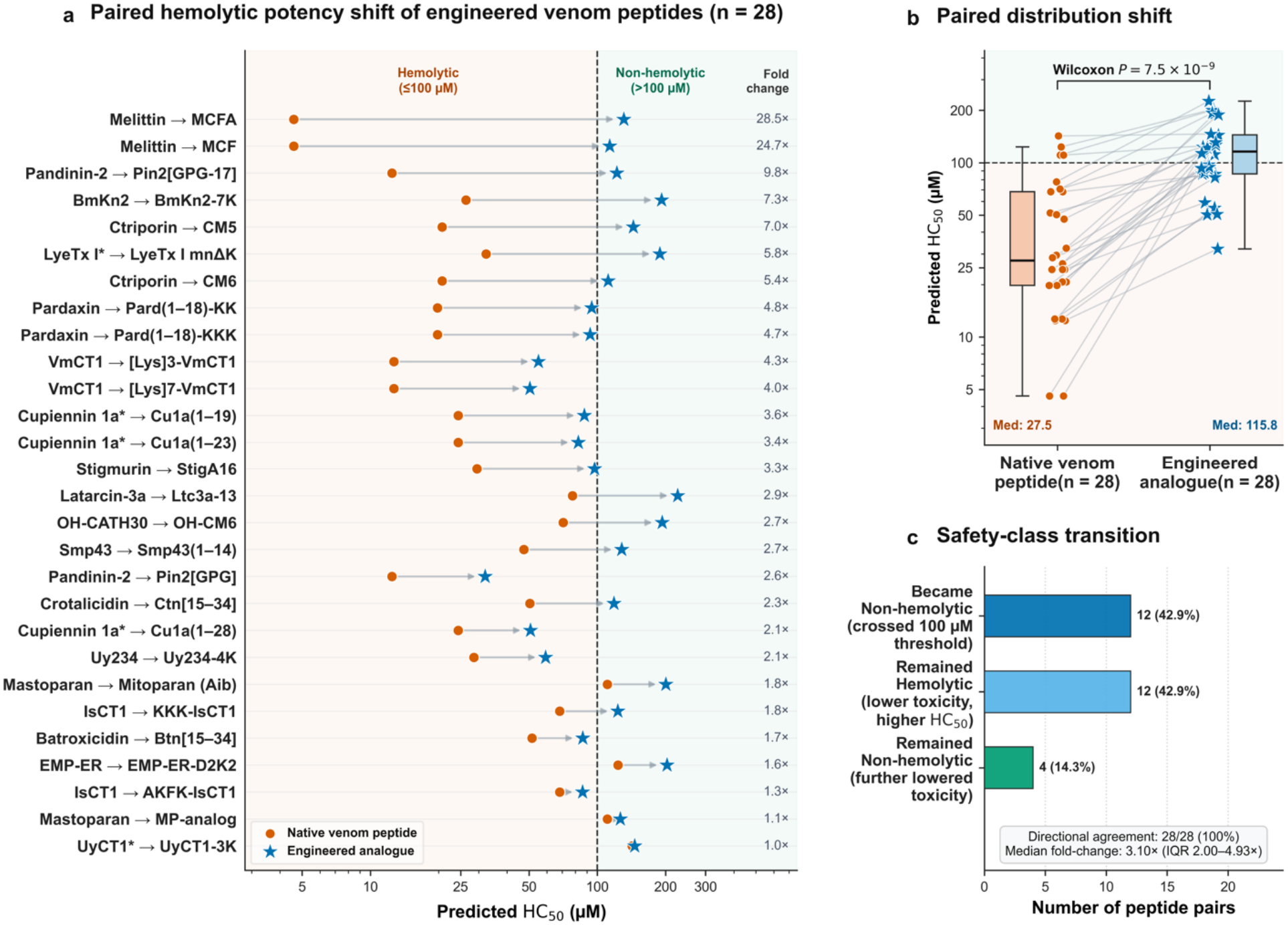
Evaluation of HemoPImod2 on engineered venom-derived therapeutic peptides (n=28 pairs). (a) Paired shift in predicted 〖HC〗_50 between native venom peptides (vermilion) and their experimentally de-hemolyzed analogs (blue), ranked by fold improvement. The dashed vertical line indicates the 100 μM hemolytic classification threshold. Asterisks (*) denote native scaffolds present in the HemoPImod2 dataset; all 28 engineered analogs are strictly unseen. (b) Paired distribution comparison of predicted 〖HC〗_50 between native and engineered analogs. (c) Distribution of safety-class transitions across the 28 pairs.

At the 100*μM* threshold, 14 pairs (41.2%) transitioned from hemolytic to non-hemolytic, 16 (47.1%) showed reduced toxicity within the hemolytic regime, and 4 (11.8%) already weakly hemolytic peptides gained further safety margins (Figure 4c). HemoPImod2 accurately captured major de-hemolysis benchmarks across diverse scaffolds, including honeybee melittin analogues (MCF,; MCFA,) as well as engineered scorpion, spider, and snake toxins such as Pin2[GPG-17] ( ), BmKn2-7K ( ), and Ctn[15–34] ( ). Together, these results confirm that HemoPImod2 reliably captures toxicity shifts across diverse modifications, supporting its use in prioritizing safer peptide analogs prior to experimental validation.

### 3.10 Community Resources and Deployment

To facilitate practical use of the developed models, HemoPImod2 has been implemented as a freely available web server and a standalone Python package. The web server provides access to the best-performing models and enables users to submit one or more chemically modified peptides in MAP format. The submitted MAP sequences are processed through the corresponding feature-generation pipelines, and the predicted hemolytic potency is reported as *HC*_50_. For the structure-based model, submissions are restricted to one peptide per job owing to the computational cost of structure processing.

#### 3.10.1 Prediction and Design

In addition to prediction, HemoPImod2 provides a design module to assist the selection of safer analogs during peptide optimization. For a submitted MAP-annotated peptide, the module enumerates analogs, single-residue substitutions at each position. Each analog is re-annotated and passed through the same feature-generation and sequence-based prediction pipeline used for single-peptide prediction, so that analogs and the parent peptide are scored under identical conditions. The module returns a ranked table reporting each analogue’s annotation, the change relative to the parent peptide, and the predicted *HC*_50_, allowing the predicted effect of each modification to be read directly against the query peptide.

For users requiring local or high-throughput analysis, a standalone Python package is also provided. The package includes best sequence, chemistry-based models, and structure-based prediction model developed using PEPstrMOD2-derived structural features. For structure-based prediction, users can provide a compatible peptide structure in PDB format as input. This provides an additional prediction option when a three-dimensional structure is available. The package supports batch processing and can be integrated into automated peptide screening and computational peptide-design workflows. Together, the web server and Python package provide complementary options for quantitative prediction of hemolytic potency in chemically modified peptides.

#### 3.10.2 Inter-platform availability

To support reproducible use across computing environments, HemoPImod2 is distributed through several independent channels. The source code and trained models are maintained in a public GitHub repository (https://github.com/raghavagps/HemoPImod2), with versioned archives of the package and the pre-trained model files also available directly from the web server. The Python package is released on PyPI (`pip install hemopimod2`) and on Anaconda, and is additionally packaged as a Bioconda recipe, making it installable through the Conda ecosystem (`conda install drv01::hemopimod2`) and through Pixi for projects (`pixi global install hemopimod2`) that require reproducible, lock-file-based environments. For containerised deployment, pre-built images are available from Docker Hub (`docker pull drv01/hemopimod2:latest`) and as BioContainers images, together with an Apptainer/Singularity image for use on high-performance computing systems where Docker is not permitted. An interactive Google Colab notebook is also provided for users who prefer to run predictions without local installation. Distributing the package through these channels allows HemoPImod2 to be incorporated into workflow managers such as Nextflow into institutional HPC pipelines, without manual dependency resolution (https://webs.iiitd.edu.in/raghava/hemopimod2/download.php).

## 4. Discussion

Peptide therapeutics offer high target specificity and potency, yet clinical translation is frequently hindered by proteolytic instability, short circulating half-life, aggregation, and dose-limiting hemolytic toxicity^106,107^. While chemical modifications improve pharmacokinetic properties, they also alter peptide–membrane interactions and hemolytic risk, making early computational screening valuable prior to synthesis^108^. Existing tools either ignore chemical modifications by treating peptides as canonical sequences (such as HemoPI2) or perform binary classification only from pre-computed 3D structures (such as HemoPI-MOD)^52,62^. HemoPImod2 addresses these limitations by quantitatively predicting *HC*_50_ directly from MAP-annotated sequences without requiring user-supplied structures, while systematically benchmarking sequence, chemical, structural, and language-model representations.

Compositional analysis showed a higher mean lysine (K) frequency in non-hemolytic peptides (22.2% vs. 17.2%), aligning with both membrane biophysics and peptide-engineering practice. Because mammalian erythrocyte membranes are largely zwitterionic, nonspecific hemolysis is governed primarily by overall hydrophobicity and amphipathicity rather than net positive charge alone; conversely, K residues favor electrostatic selectivity toward anionic bacterial membranes while reducing hydrophobic insertion into erythrocytes^51,52,55^. Moreover, public hemolysis databases contain numerous analog series in which K substitutions were deliberately introduced to disrupt hydrophobic faces and detoxify lytic parent peptides. Accordingly, K enrichment in the non-hemolytic class reflects both biophysical selectivity and rational design-series bias rather than a purely causal anti-hemolytic effect. Correlation analysis shows no single descriptor exhibited a strong linear association with *pHC*_50_ (|*R*| < 0.40), whereas features capturing polarity, solvent accessibility, molecular topology, charge distribution, and hydrophobic surface area showed moderate associations, supporting the use of nonlinear multivariate models.

The Benchmarking Dataset provided a comparison of molecular representations for quantitative *pHC*_50_ prediction. Structure-based Mordred descriptors showed the strongest predictive performance. In the case of the Expanded dataset, chemical-based Mordred descriptors remained among the strongest-performing representations, and feature selection identified a compact 100-descriptor XGB model (XGB-100) that provided quantitative prediction without requiring three-dimensional structure generation. This is particularly relevant for practical application because PEPstrMOD2 does not support all chemical modifications represented in the curated dataset. The Expanded Dataset analysis therefore demonstrates that chemistry-aware prediction can be performed directly from MAP-encoded peptide information while avoiding dependence on predicted PDB structures.

Incorporating explicit modification flags combining stereochemical descriptors (D/L counts and D-residue ratio) with binary terminal and cyclization indicators consistently improved all sequence-composition models over their unmodified counterparts (Table 3). Many routine modifications, including N-terminal acetylation, C-terminal amidation, and D-amino acid substitution, alter charge distribution, conformational stability, and membrane affinity without changing primary amino acid composition. Without explicit modification encoding, sequence-based descriptors assign identical feature vectors to chemically distinct variants. Previous experimental studies support this observation. For example, C-terminal amidation reduced the *HC*_50_ of the peptide GFMKYIGPLIPHAVKAISKLI from 120 to 45 µM, while amidation of KRFKKFFKKVKKSVKKRLKKIFKKPMVIGVTIPF increased hemolysis from 10% at 25 µM to 70% at 12.5 µM, despite no change in the amino acid sequence^33,109,110^. These examples illustrate that chemically modified peptides with identical sequences can exhibit substantially different hemolytic activities, underscoring the importance of explicitly representing chemical modifications in predictive models. Although peptide modifications are widely used to enhance biological activity and stability, to our knowledge this study provides the first systematic computational evaluation of how explicit chemical-modification information affects quantitative prediction of hemolytic potency.

Ablation analysis of XGB-100 further showed that predictive accuracy depends on integrating complementary physicochemical properties rather than a single descriptor family. Sequential removal of top-ranked descriptors produced gradual rather than abrupt declines in accuracy, indicating substantial redundancy among correlated features. While electronic and charge-distribution descriptors accounted for the largest individual share of predictive performance, no single descriptor class matched the full 100-feature model, justifying retention of the complete XGB-100 feature set for deployment.

Chemical language models underperformed descriptor-based models across both datasets, likely because foundation models trained predominantly on small drug-like molecules poorly represent peptidic chemical space and cannot be effectively fine-tuned on ∼1,900 peptide sequences. By contrast, the protein language model ESM2-t6 achieved competitive accuracy on the Benchmarking Dataset (*R* 0.602) matching or exceeding composition-plus-flag models despite operating solely on unmodified canonical sequences before trailing descriptor models on the Expanded Dataset (*R* 0.500). Descriptor-based representations therefore remain more reliable when chemical modifications must be explicitly resolved. Comparison with the previously reported framework highlights the advantages of HemoPImod2. The improved performance is likely attributable to the substantially expanded and carefully curated dataset, the inclusion of quantitative hemolytic measurements, and the systematic evaluation of multiple molecular representations. Unlike HemoPI-MOD, which relied exclusively on structure, HemoPImod2 demonstrates that sequence composition, combined with modification flags and molecular chemistry, yields more informative representations for predicting hemolytic toxicity, eliminating the need for three-dimensional structural models and thereby simplifying high-throughput peptide screening.

Overall test-set accuracy does not always show whether a model is useful for peptide optimization, where the goal is to predict how small edits to the same sequence change its toxicity. In the venom-peptide case study, HemoPImod2 consistently tracked these toxicity drops, indicating that it responds to key changes, such as reduced hydrophobicity and charge, rather than relying solely on broad sequence similarity. Because this held true across diverse design strategies, including truncation, residue substitution, chimerization, and d-amino acid modifications, the model is well-suited to guiding peptide engineering rather than merely screening fixed libraries. In practice, this helps researchers filter out toxic analogs before synthesis, saving time and experimental cost when converting natural toxins into safer drug candidates. The results support XGB-100 and the ET sequence-based structure-independent model for quantitative prediction of hemolytic potency in chemically modified peptides, while ETR-100 provides an additional structure-dependent option when a compatible three-dimensional structure is available. Its integration into the HemoPImod2 web server and standalone Python package enables rapid screening of modified peptide candidates before experimental testing. As larger datasets become available, combining chemistry-aware descriptors with next-generation protein and chemical foundation models may further improve predictive performance and broaden the applicability of modified peptide toxicity prediction.

## 5. Limitations

Several limitations of HemoPImod2 warrant consideration. First, although our curated set of 1,924 modified peptides is the largest assembled for quantitative prediction of hemolysis, it remains modest compared with natural-peptide benchmarks. Second, compiling data across heterogeneous studies introduces irreducible assay noise from unmodeled covariates—including erythrocyte species, hematocrit, incubation conditions, and detection methods. Literature reporting practices further constrain data curation: hemolytic activity is frequently reported qualitatively, as percent hemolysis at single concentrations, as right-censored bounds (e.g., >100 μM or >1,000 μM), or with wide experimental variance, limiting the number of reliable *HC*_50_ values. Third, structure-based models depend on PEPstrMOD2 predictions, which lack force-field parameters for many modifications and have few experimental structures for validation. Finally, although HemoPImod2 defines a quantitative applicability domain in descriptor space, MAP does not cover all engineering chemistries; predictions for out-of-domain peptides or unsupported modifications (e.g., lipidation, PEGylation, or stapling) should be interpreted cautiously.

## 6. Future directions

Two methodological limitations frame priorities for future work. First, although HemoPImod2 defines a quantitative applicability domain in descriptor space, predictions for out-of-domain peptides or for unsupported modifications, such as lipidation, PEGylation, and stapling, should be interpreted with caution. Second, experimental covariates including erythrocyte species, hematocrit, and incubation time are inconsistently reported in public databases and remain unmodeled, introducing irreducible assay noise. Addressing these gaps will require expanding training datasets with broader modification chemistries and standardized assay metadata. Because erythrocyte membrane composition varies across mammalian species and yields distinct *HC*_50_ values for the same peptide^111^, growing species-stratified datasets (spanning human, equine, ovine, rodent, and porcine assays) will enable organism-specific models to better guide preclinical animal selection. In parallel, advances in 3D structure prediction and experimentally resolved structures for modified peptides should strengthen structure-based modeling. Finally, the MAP representation used here provides a generalizable foundation for modeling additional therapeutic endpoints including immunogenicity, proteolytic stability, cytotoxicity, and cell penetration toward integrated, multi-objective design of safer modified peptide therapeutics.

## 7. Conclusion

Chemical modification has become a fundamental strategy for improving the stability, efficacy, and pharmacokinetic properties of therapeutic peptides. Despite their widespread use in peptide drug development, quantitative computational methods for predicting the hemolytic potency of chemically modified peptides have remained scarce, with existing tools either ignoring chemical modifications (e.g., HemoPI2) or offering binary classification only from 3D structures (e.g., HemoPI-MOD).In this study, we developed HemoPImod2, the first comprehensive computational framework for predicting the quantitative hemolytic activity (*HC*_50_) of chemically modified peptides. Using a curated dataset of experimentally validated modified peptides, we applied MAP annotation to represent modifications, including terminal modifications, D-amino acid substitutions, and peptide cyclization, across sequence-, chemistry-, and structure-based representations. Comprehensive benchmarking demonstrated that Chemistry-aware Mordred descriptors provided the strongest predictive performance, particularly when derived from PEPstrMOD2-generated structures, whereas direct structure-derived descriptors alone showed lower performance. Importantly, MAP-derived Mordred descriptors also provided strong structure-independent prediction on the Expanded Dataset. The final optimized models were integrated into a freely accessible web server and a standalone package to facilitate high-throughput screening of modified peptide candidates. Overall, HemoPImod2 fills an important gap in computational peptide design by enabling early assessment of hemolytic toxicity before peptide synthesis and experimental evaluation. We anticipate that this framework will accelerate the rational design and optimization of safer chemically modified peptide therapeutics and provide a valuable resource for the peptide research community.

## Authors’ contributions

ASR collected and processed the datasets. ASR and DRV implemented the algorithms and developed the prediction models. DRV designed and developed the front-end user interface, while SR and DRV contributed to back-end web server development and assisted with result analysis. ASR also developed the pip package and GitHub repositories. ASR and GPSR co-wrote the manuscript. GPSR conceived and supervised the project. All authors read and approved the final manuscript.

## Acknowledgments

The authors express their gratitude to the University Grants Commission (UGC) for their generous fellowships and financial support. They also thank the Department of Computational Biology, IIIT-D, New Delhi, for the excellent infrastructure and facilities. The authors would like to acknowledge the Department of Biotechnology (DBT) for the infrastructure grant awarded to the institute. The current work has been supported by the Department of Biotechnology (DBT) grant BT/PR40158/BTIS/137/24/2021. Furthermore, they would like to acknowledge drawio.com for creating the figures used in this work and for using Generative AI to enhance the manuscript’s language.

## Author’s Biography

1. Anand Singh Rathore is currently pursuing a Ph.D. in Computational Biology at the Department of Computational Biology, Indraprastha Institute of Information Technology, New Delhi, India.
2. Dev Raj Verma is currently pursuing a Ph.D. in Computational Biology at the Department of Computational Biology, Indraprastha Institute of Information Technology, New Delhi, India.
3. Sahil Raina is pursuing a Ph.D. in Computational Biology at the Department of Computational Biology, Indraprastha Institute of Information Technology, New Delhi, India.
4. Gajendra P. S. Raghava is currently serving as a Professor and Head of the Department of Computational Biology at Indraprastha Institute of Information Technology, New Delhi, India.

## Data Availability

The datasets generated for this study can be accessed on the ‘HemoPImod2’ web server at https://webs.iiitd.edu.in/raghava/hemopimod2/download.php, publicly available on GitHub https://github.com/raghavagps/HemoPImod2.

## Code availability

The source code for this study is publicly available on GitHub and can be found at https://github.com/raghavagps/HemoPImod2, the ‘HemoPImod2’ web server at https://webs.iiitd.edu.in/raghava/hemopimod2/download.php.

