## Supplementary Data for "HemoPImod2: Prediction of Hemolytic Potency of Chemically Modified Peptides"

**Mailing Address of Authors**

Anand Singh Rathore: anandr@iiitd.ac.in ORCID: https://orcid.org/0009-0004-8907-7174

Dev Raj Verma: devv@iiitd.ac.in ORCID: https://orcid.org/0000-0002-3622-8811

Sahil Raina: sahilr@iiitd.ac.in ORCID: https://orcid.org/0009-0003-6261-9722

Gajendra P. S. Raghava (GPSR): raghava@iiitd.ac.in ORCID: https://orcid.org/0000-0002-8902-2876

[*]**Corresponding Author**

Prof. Gajendra P. S. Raghava

Professor

Department of Computational Biology

Indraprastha Institute of Information Technology, Delhi

New Delhi, India – 110020

Phone: 011-26907444

Email: raghava@iiitd.ac.in

Website: http://webs.iiitd.edu.in/raghava/

### Index Table



| Table | Content | Page No. |
| --- | --- | --- |
| ***Supplementary Figure S1*** | List of all the composition-based features computed from Pfeature standalone, along with vector length. | 3 |
| ***Supplementary Table S1*** | List of all the additional modification descriptors and fingerprints. | 3 |
| ***Supplementary Table S1.1*** | List of all the SMILE-based descriptors and fingerprints, along with vector length. | |
| ***Supplementary Table S2*** | Definitions of the top correlated descriptors in each feature category. | 4 |
| ***Supplementary Table S3*** | Best-performing sequence/composition-, SMILES-, structure-, and protein language model-based regressors | 5 |
| ***Supplementary Table S4*** | Top 100 Mordred descriptors selected for the XGB-100 regression model | 5 |
| ***Supplementary Table S5*** | Performance of the XGB-100 (Mordred-based XG Boost) under different ablation strategies. | 6 |
| ***Supplementary Table S6*** | Curated benchmark of 28 paired native and engineered venom-derived peptides used for the HemoPImod2 case study. | 8 |

#### ***Supplementary Figure S1: List of all the composition-based features computed from Pfeature standalone, along with vector length.***

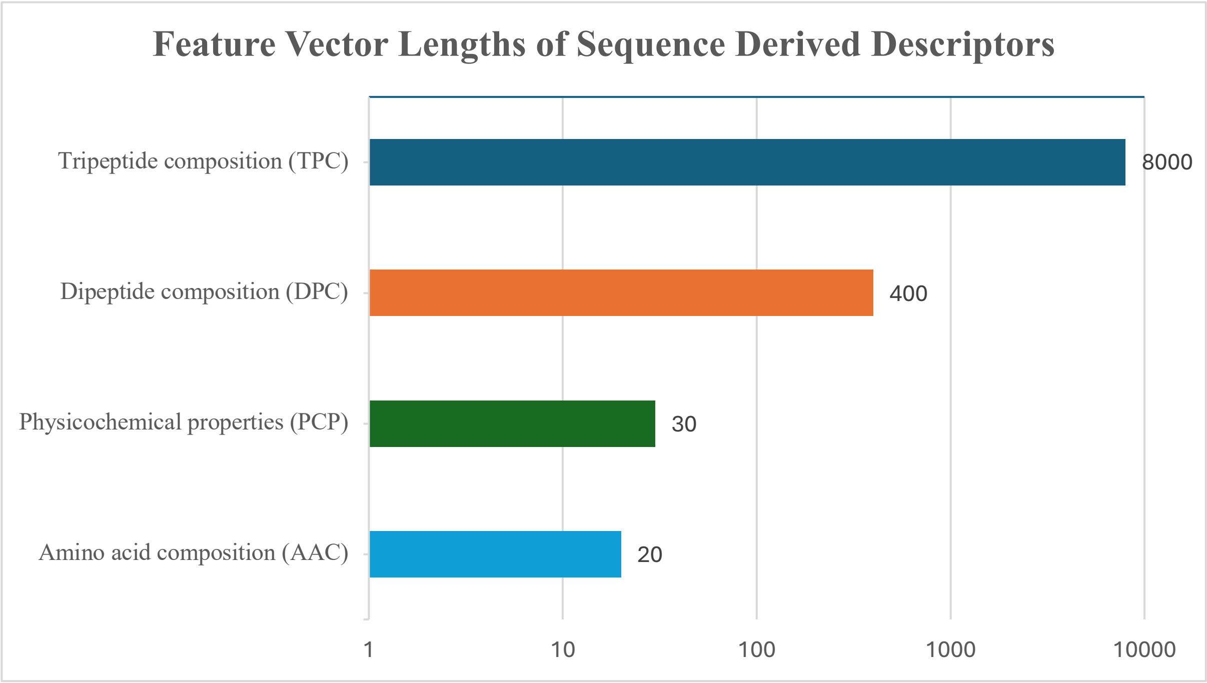


#### ***Supplementary Table S1: List of all the Additional modification descriptors and fingerprints.***

| **Features** | **Example Sequence** | |
| --- | --- | --- |
| | **KLALK{d}L{d}ALKKLA{ct:Amid}{nt:Acet}** | **GIMRVFKGSFLDRLKCKISGGC{cyc:N-C}** |
| **total_D_count** | 2 | 0 |
| **total_L_count** | 10 | 22 |
| **D_ratio** | 0.166 | 0 |
| **ct:Amid** | 1 | 0 |
| **cyc:N-C** | 0 | 1 |
| **{d}** | 1 | 0 |
| **nt:Acet** | 1 | 0 |

#### ***Supplementary Table S1.1: List of all the SMILE-based descriptors and fingerprints, along with vector length.***

| Category | Number of descriptors | Examples |
| --- | --- | --- |
| **RDKit 2D** | 217 | Atom counts, bond counts, Lipinski, BCUT, ring descriptors, topological indices |
| **Morgan fingerprints** | 2048 bits | Circular fingerprints (ECFP-like) |
| **Mordred 2D** | 1613 | Constitutional, topological, Distance, Adjacency and Connectivity Matrices, Electrotopological State (E-State), MOE-type Descriptors |

#### ***Supplementary Table S2: Definitions of the top correlated descriptors in each feature category***

Supplementary Tables S2.1–S2.4 give definitions for the descriptors listed in Table 2 of the main text, namely the ten most strongly correlated descriptors in each feature category: sequence and composition descriptors computed with Pfeature (S2.1), chemical descriptors computed with Mordred (S2.2) and RDKit (S2.3), and descriptors derived from predicted three-dimensional structures (S2.4). Correlation coefficients are reported in Table 2 and are not repeated here. Because $pHC_{50}$ is the negative logarithm of $HC_{50}$, a positive correlation identifies a descriptor associated with greater hemolytic potency and a negative correlation one associated with reduced potency. Descriptors in S2.1–S2.3 were evaluated on the Expanded Dataset and those in S2.4 on the Benchmarking Dataset, for which predicted structures were available.

**Table S2.1. Definitions of the top-ranked sequence and composition descriptors computed with Pfeature.**

| Pfeature Features | Definition |
| --- | --- |
| PCP_PC | Physicochemical Property (PCP) descriptor corresponding to the composition of positively charged residues. |
| PCP_BS | Physicochemical Property (PCP) descriptor corresponding to the composition of basic residues. |
| PCP_HL | Physicochemical Property (PCP) descriptor corresponding to the composition of hydrophilic residues. |
| PCP_NE_pH | Physicochemical Property (PCP) descriptor corresponding to the composition of neutral residues, defined based on pH. |
| PCP_NE | Physicochemical Property (PCP) descriptor corresponding to the composition of neutral (uncharged) residues. |
| TPC_NVK | Tripeptide Composition (TPC) descriptor representing the frequency of the Asn-Val-Lys (N-V-K) tripeptide, normalized by the number of overlapping tripeptides in the sequence ($L - 2$). |

| | |
|---|---|
| AAC_K | Amino Acid Composition (AAC) descriptor representing the composition of lysine (K) in the peptide sequence. |
| TPC_IDG | Tripeptide Composition (TPC) descriptor representing the frequency of the Ile-Asp-Gly (I-D-G) tripeptide, normalized by the number of overlapping tripeptides in the sequence. |
| TPC_DGA | Tripeptide Composition (TPC) descriptor representing the frequency of the Asp-Gly-Ala (D-G-A) tripeptide, normalized by the number of overlapping tripeptides in the sequence. |
| DPC1_KK | Dipeptide Composition (DPC) descriptor representing the frequency of the Lys-Lys (K-K) dipeptide, normalized by the number of overlapping dipeptides in the sequence. |

**Table S2.2. Definitions of the top-ranked chemical descriptors computed with Mordred.**

| Mordred Features | Definition |
|---|---|
| PEOE_VSA6 | Sum of van der Waals surface area of atoms with Gasteiger partial charges between −0.10 and −0.05. |
| Xc-3dv | Third-order valence cluster connectivity index weighted by valence electrons. |
| Xpc-5dv | Fifth-order valence path-cluster connectivity index weighted by valence electrons. |
| Xpc-4dv | Fourth-order valence path-cluster connectivity index weighted by valence electrons. |
| Xpc-6dv | Sixth-order valence path-cluster connectivity index weighted by valence electrons. |
| ATSC3v | Centered Broto–Moreau autocorrelation at lag 3 weighted by van der Waals volume. |
| SsssCH | Electrotopological state descriptor for tertiary carbon atoms bonded to three other carbon atoms. |
| ATSC7pe | Centered Broto–Moreau autocorrelation at lag 7 weighted by Pauling electronegativity. |
| ATSC7are | Centered Broto–Moreau autocorrelation at lag 7 weighted by Allred–Rochow electronegativity. |
| ATSC7se | Centered Broto–Moreau autocorrelation at lag 7 weighted by Sanderson electronegativity. |

**Table S2.3. Definitions of the top-ranked chemical descriptors computed with RDKit.**

| RDKit Features | Definition |
|---|---|
| PEOE_VSA6 | Sum of van der Waals surface area of atoms with Gasteiger partial charges between −0.10 and −0.05. |
| SlogP_VSA3 | Sum of van der Waals surface area of atoms with Wildman–Crippen LogP contributions within a defined range (VSA bin 3). |
| Chi2n | Second-order Chi ($\chi$) connectivity index calculated using the ordinary (non-valence) molecular graph. |
| EState_VSA6 | Sum of van der Waals surface area of atoms whose electrotopological state (E-State) values fall within descriptor bin 6. |
| Chi2v | Second-order Chi ($\chi$) connectivity index weighted by atomic valence. |
| BCUT2D_LOGPLOW | Lowest eigenvalue of the BCUT matrix weighted by atomic LogP contributions. |
| VSA_EState7 | Sum of electrotopological state values for atoms whose van der Waals surface area falls within VSA bin 7. |
| MinEStateIndex | Minimum electrotopological state (E-State) value among all atoms in the molecule. |
| HallKierAlpha | Hall–Kier alpha value, a molecular shape correction factor based on atom type and hybridization. |
| VSA_EState5 | Sum of electrotopological state values for atoms whose van der Waals surface area falls within VSA bin 5. |

**Table S2.4. Definitions of the top-ranked descriptors derived from predicted three-dimensional structures.**

| Structural Features | Definition |
|---|---|

| | |
|---|---|
| nonpolar_sasa | Solvent-accessible surface area (SASA) contributed by nonpolar atoms or residues. |
| nonpolar_residues | Total number of nonpolar amino acid residues in the peptide. |
| nonpolar_fraction | Fraction of amino acid residues that are nonpolar. |
| hydrophobicity_mean_Eisenberg | Mean hydrophobicity of the peptide calculated using the Eisenberg hydrophobicity scale. |
| sequence_mw_kda | Molecular weight of the peptide sequence expressed in kilodaltons (kDa). |
| contact_order_15.0Å | Average sequence separation of residue pairs whose atoms are within a 15 Å distance threshold. |
| avg_isoelectric_point | Average theoretical isoelectric point (pI) of the peptide. |
| freq_LYS | Frequency (or proportion) of lysine (K) residues in the peptide sequence. |
| charge_density | Net peptide charge normalized by sequence length or molecular size. |
| charged_fraction | Fraction of amino acid residues that are positively or negatively charged. |

#### *Supplementary Table S3: Best-performing sequence/composition-, SMILES-, structure-, and protein language model-based regressors.*

**Supplementary Table S3.1. Comparison of the best-performing feature-based regressors ( SMILES-, chemical-based, and sequence- based) on the benchmarking dataset inclusive of modifications.**

| **Features** | | **ML Model** | **Cross-validation** | | | | **Independent** | | | |
|---|---|---|---|---|---|---|---|---|---|---|
| | | | **MAE** | **RMSE** | $R^2$ | $R$ | **MAE** | **RMSE** | $R^2$ | $R$ |
| **Mordred** | Structure SMILES | ET | **0.337** | **0.466** | **0.410** | **0.641** | **0.325** | **0.454** | **0.426** | **0.654** |
| | MAP SMILES | RF | 0.346 | 0.478 | 0.379 | 0.619 | 0.338 | 0.466 | 0.397 | 0.639 |
| **Sequence** | AAC | ET | 0.326 | 0.482 | 0.370 | 0.614 | 0.354 | 0.485 | 0.345 | 0.593 |
| | PCP | RF | 0.355 | 0.488 | 0.353 | 0.594 | 0.346 | 0.483 | 0.350 | 0.597 |
| | DPC | RF | 0.348 | 0.487 | 0.355 | 0.596 | 0.355 | 0.486 | 0.342 | 0.585 |

(Abbreviations: MAE, Mean Absolute Error; RMSE, Root Mean Squared Error; $R^2$, Coefficient of Determination; r, Pearson Correlation Coefficient.)

**Supplementary Table S3.2. Comparison of the best-performing feature-based regressors ( SMILES-, and sequence- based) on the extended dataset inclusive of modifications.**

| **Features** | | **ML Model** | **Cross-validation** | | | | **Independent** | | | |
|---|---|---|---|---|---|---|---|---|---|---|
| | | | **MAE** | **RMSE** | $R^2$ | $R$ | **MAE** | **RMSE** | $R^2$ | $R$ |
| **Mordred** | SMILES | RF | 0.367 | 0.506 | 0.399 | 0.632 | 0.378 | 0.516 | 0.353 | 0.600 |
| **Sequence** | AAC | ET | 0.342 | 0.482 | 0.455 | 0.679 | 0.365 | 0.513 | 0.362 | 0.602 |
| | DPC | RF | 0.369 | 0.510 | 0.390 | 0.626 | 0.380 | 0.516 | 0.352 | 0.594 |
| | AAC + DPC | RF | 0.364 | 0.507 | 0.397 | 0.631 | 0.382 | 0.515 | 0.355 | 0.599 |

(Abbreviations: MAE, Mean Absolute Error; RMSE, Root Mean Squared Error; $R^2$, Coefficient of Determination; r, Pearson Correlation Coefficient.)

### *Supplementary Table S4: Top 100 Mordred descriptors selected for the XGB-100 regression model*

**Supplementary Table S4: Top 100 Mordred descriptors selected for the XGB-100 regression model using the permutation-based feature selection method. Descriptors are listed in decreasing order of importance from left to right.**

| | | | | | | | | | |
|---|---|---|---|---|---|---|---|---|---|
| ATSC3v | PEOE_VSA6 | ATSC6i | AATS8p | ETA_dEpsilon_D | MATS2p | AMID_N | Xc-3dv | NsssCH | GATS2v |
| MAXdO | GATS4d | AATS3i | MDEC-11 | Xpc-5dv | MATS2v | ETA_shape_y | ZMIC1 | AATSC0d | AATS1i |
| GATS2p | RNCG | BCUTd-1h | SsCH3 | ATSC7m | GATS1are | MINsOH | ATSC4p | VMcGowan | MAXaasC |
| AATSC0v | RPCG | BCUTdv-1l | ATSC7Z | ATSC1d | VE1_A | AXp-6d | ETA_beta_ns | ATSC7s | ZMIC2 |
| EState_VSA6 | MDEN-11 | GATS6p | MINsNH2 | GATS4dv | MAXsCH3 | ATSC8m | ATSC8p | ATSC6dv | FilterItLogS |
| apol | EState_VSA2 | AETA_eta | MATS2se | BCUTse-1l | GATS8d | BCUTv-1l | ATSC6s | GATS7m | ATSC2d |
| GATS2pe | AATS3p | MAXsNH2 | GATS8p | ATSC3p | ETA_epsilon_5 | MAXssCH2 | BCUTp-1l | MAXdssC | MINdO |
| ZMIC3 | AATSC5c | ATSC7i | piPC5 | AATSC5p | SsOH | ATSC5i | AATS5p | AATSC2v | AATSC2p |
| MATS8Z | EState_VSA5 | AATS0i | JGI5 | GATS1c | AATS5i | ATSC0p | JGI9 | AATSC2se | JGI7 |
| ETA_dAlpha_B | ATSC2c | MATS8m | ZMIC5 | AATSC3v | MATS2d | GATS4p | AATSC8c | GATS5v | piPC9 |

### *Supplementary Table S5: Performance of the XGB-100 (Mordred-based XG Boost) under different ablation strategies.*

**Supplementary Table S5.1. Performance of the XGB-100 regression model following sequential removal of the highest-ranked Permutation-selected Mordred descriptors on test set.**

| Model | Feature Count | MAE | RMSE | $R^2$ | $R$ |
|---|---|---|---|---|---|
| **XGB** | 100 (Baseline) | 0.365 | 0.501 | 0.390 | 0.625 |
| **XGB** | 90 (Dropped Top 10) | 0.382 | 0.523 | 0.335 | 0.580 |
| **XGB** | 80 (Dropped Top 20) | 0.389 | 0.529 | 0.320 | 0.567 |
| **XGB** | 70 (Dropped Top 30) | 0.386 | 0.525 | 0.330 | 0.575 |
| **XGB** | 60 (Dropped Top 40) | 0.381 | 0.515 | 0.357 | 0.597 |
| **XGB** | 50 (Dropped Top 50) | 0.377 | 0.510 | 0.368 | 0.607 |
| **XGB** | 40 (Dropped Top 60) | 0.386 | 0.520 | 0.343 | 0.586 |

| | | | | | |
|---|---|---|---|---|---|
| **XGB** | 30 (Dropped Top 70) | 0.388 | 0.531 | 0.315 | 0.564 |
| **XGB** | 20 (Dropped Top 80) | 0.398 | 0.532 | 0.313 | 0.561 |
| **XGB** | 10 (Dropped Top 90) | 0.433 | 0.577 | 0.193 | 0.460 |

(Abbreviations: MAE, Mean Absolute Error; RMSE, Root Mean Squared Error; $R^2$, Coefficient of Determination; r, Pearson Correlation Coefficient.)

**Supplementary Table S5.2. Performance of the XGB-100 regression model using individual Mordred descriptor categories evaluated independently on test set.**

| Model | Descriptor Categories | Feature Count | MAE | RMSE | $R^2$ | $R$ |
|---|---|---|---|---|---|---|
| **XGB** | Set 1: Electronic & Charge Distribution | 22 | 0.375 | 0.513 | 0.362 | 0.602 |
| **XGB** | Set 2: Electronegativity and Ionization | 13 | 0.415 | 0.566 | 0.221 | 0.495 |
| **XGB** | Set 3: Steric Bulk Polarizability Mass | 28 | 0.416 | 0.567 | 0.219 | 0.489 |
| **XGB** | Set 4: Topology Shape Connectivity | 20 | 0.396 | 0.532 | 0.312 | 0.562 |
| **XGB** | Set 5: Atom Type Functional Environment | 17 | 0.414 | 0.554 | 0.256 | 0.511 |

(Abbreviations: MAE, Mean Absolute Error; RMSE, Root Mean Squared Error; $R^2$, Coefficient of Determination; r, Pearson Correlation Coefficient.)

**Supplementary Table S5.3. Performance of the XGB-100 regression model using cumulative addition of Mordred descriptor categories on test set. A denotes the cumulative combination of Sets 1–3 prior to sequential addition of the remaining descriptor sets.***

| Model | Descriptor Categories | Feature Count | MAE | RMSE | $R^2$ | $R$ |
|---|---|---|---|---|---|---|
| **XGB** | Set 1 | 22 | 0.375 | 0.513 | 0.362 | 0.602 |
| **XGB** | Set 1 + Set 2 | 35 | 0.377 | 0.519 | 0.345 | 0.588 |
| **XGB** | Set 1 + Set 2 + Set 3 | 63 | 0.379 | 0.523 | 0.337 | 0.582 |
| **XGB** | A* + Set 4 | 83 | 0.376 | 0.518 | 0.35 | 0.592 |
| **XGB** | A* + Set 4 + Set 5 | 100 | 0.365 | 0.501 | 0.39 | 0.625 |

(Abbreviations: A* = Set 1 + Set 2 + Set 3; MAE, Mean Absolute Error; RMSE, Root Mean Squared Error; $R^2$, Coefficient of Determination; r, Pearson Correlation Coefficient.)

#### *Supplementary Table S6: Curated benchmark of 28 paired native and engineered venom-derived peptides used for the HemoPImod2 case study.*

| Peptide Name | Source | Native Sequence | Reported Hemolysis | Predicted $HC_{50}$ (µM) | | Modified Sequence | Predicted $HC_{50}$ (µM) | | Reported Hemolysis | Reference |
|---|---|---|---|---|---|---|---|---|---|---|
| | | | | **Sequence model** | **Structure model** | | **Sequence model** | **Structure model** | | |
| **BmKn2** | Scorpion, Mesobuthus martensii | FIGAIARLLSKIF{ct:Amid} | 17.13 µg/mL, Also 91.8% hemolysis at 25 µg/mL (Human) | 26.36 | 91.521 | FIKKIAKLLKKIF{ct:Amid} | 192.07 | 154.965 | 12.2% at 100 µg/mL (Human) | [83,84] |

| | | | | | | | | | | |
|---|---|---|---|---|---|---|---|---|---|---|
| **Stigmurin** | Scorpion, Tityus stigmurus | FFSLIPSLVGGLISAFK-NH2 | 3% at 75 µM (Human O+ RBC) | 29.50 | 37.809 | FFSLKPSLVKGLKSAFK{ct:Amid} | 97.28 | 150.497 | ~30% at 75 µM (Human O+ RBC) | [85,86] |
| **Smp43** | Scorpion, Scorpio maurus palmatus | GVWDWIKKTAGKIWNSEPVKALKSQALNAAKNFVAEKIGATPS | Reported as 'non-haemolytic' at all tested doses | 47.48 | 28.68 | GVWDWIKKTAGKIW{ct:Amid} | 128.05 | 104.498 | 10% at 75 µg/mL (Human RBC) | [87,88] |
| **EMP-ER** | Solitary wasp, Eumenes rubrofemoratus | FDIMGLIKKVAGAL{ct:Amid} | 50% 230.6 ± 3.7 µM (rat RBC); ~2×10^-4 M (mouse RBC) | 123.39 | 118.505 | FKIMGLIKKVAGAL{ct:Amid} | 202.78 | 203.047 | 25-50% at 50 µg/mL (Human O+ RBC) | [89] |
| **Batroxicidin** | Fer-de-lance pit viper, Bothrops atrox | KRFKKFFKKLKNSVKKRVKKFFRKPRVIGVTFPF | 10% at 12.5 µM (Human RBC) | 51.53 | 70.238 | KKRVKKFFRKPRVIGVTFPF | 86.32 | 162.49 | Hemolytic IC50 > 128 µM (50% not reached up to 128 µM) (mouse RBC) | [90,91] |
| **Ctriporin** | Scorpion, Chaerilus tricostatus | FLWGLIPGAISAVTSLIKK{ct:Amid} | 90.6 ± 11.8% at 256 µg/mL (Human RBC) | 20.69 | 14.746 | FLWKLIPKAIKKVKSLIKK{ct:Amid} | 144.05 | 102.314 | 9.8 ± 0.6% at 256 µg/mL (Human RBC) | [92] |
| **Ctriporin** | Scorpion, Chaerilus tricostatus | FLWGLIPGAISAVTSLIKK{ct:Amid} | 90.6 ± 11.8% at 256 µg/mL (Human RBC) | 20.69 | 14.746 | FLWKLIPKAIKKVKKLIKK{ct:Amid} | 111.62 | 100.19 | 8.1 ± 1.9% at 256 µg/mL (Human RBC) | [92] |
| **IsCT1** | Scorpion, Opisthacanthus madagascariensis | ILGKIWEGIKSLF{ct:Amid} | 50% at 43.59 µg/mL (Human RBC) | 68.26 | 39.012 | ALKKFWEKIKSLF{ct:Amid} | 86.03 | 61.436 | Reported reduced toxicity | [93] |
| **IsCT1** | Scorpion, Opisthacanthus madagascariensis | ILGKIWEGIKSLF{ct:Amid} | 50% at 43.59 µg/mL (Human RBC) | 68.26 | 39.012 | ILKKIWKGKKSLF{ct:Amid} | 123.16 | 168.309 | No hemolysis on mouse RBCs | [93] |
| **Crotalicidin** | Pit viper, Crotalus durissus terrificus | KRFKKFFKKVKKSVKKRLKKIFKKPMVIGVTIPF{ct:Amid} | 10% hemolysis at 25 µM (Human RBC) | 50.43 | 67.567 | KKRLKKIFKKPMVIGVTIPF{ct:Amid} | 118.42 | 130.444 | Nonhemolytic up to 64 µM (Human RBC) | [33] |
| **Pandinin-2** | Emperor Scorpion, P. imperator | FWGALAKGALKLIPSLFSSFSKKD | 50% at 3.3 µM (Human RBC) | 12.45 | 11.314 | FWGLKGLKGPGKFSKKL | 121.80 | 137.116 | 0% at 100 µM (Human RBC) | [94] |
| **Pandinin-2** | Emperor Scorpion, P. imperator | FWGALAKGALKLIPSLFSSFSKKD | 50% at 3.3 µM (Human RBC) | 12.45 | 11.314 | FWGALAKGALKLIGPGSLFSSFSKKD | 32.03 | 46.313 | 50% at 46.6 µM (Human RBC) | [94] |
| **Mastoparan** | Wasp Venom, V. lewisii | INLKALAALAKKIL-NH2 | 50% at 82.9 ± 3.8 µM (human RBC); 242.5 ± 2.6 µM (rat RBC) | 110.67 | 141.743 | INLKKLAKLKKIL{ct:Amid} | 200.35 | 251.686 | ~40% at 100 µM (mice RBC) | [95] |
| **Mastoparan** | Wasp Venom, V. lewisii | INLKALAALAKKIL{ct:Amid} | 50% at 82.9 ± 3.8 µM (human RBC); 242.5 ± 2.6 µM (rat RBC) | 110.67 | 141.743 | INWKGIAAKAKKLL{ct:Amid} | 126.38 | 203.608 | 50 % at 349.4 ± 4.9 (Human RBC) | [96] |
| **Latarcin-3a** | Spider, Lachesana tarabaevi | SWKSMAKKLKEYMEKLKQRA | 50% 127 µg/mL (80% hemolysis at 128 µg/mL) (Mouse RBC) | 77.68 | 163.026 | LAKKLAKYLKKAL | 225.78 | 405.468 | <20% hemolysis at 4–128 µg/mL (Mouse RBC) | [97] |
| **Uy234** | Scorpion, *Urodacus yaschenkoi* | FPFLLSLIPSAISAIKRL{ct:Amid} | 50% at 104.50 µM (10% at 55.14 µM; 90% at 198.04 µM) (Pig RBC) | 28.56 | 31.259 | FPFLKLSLKIPKSAIKSAIKRL{ct:Amid} | 59.11 | 32.307 | 50% at 1726 µM (10% at 149.75 µM) (Pig RBC) | [98] |
| **UyCT1*** | Scorpion, *Urodacus yaschenkoi* | GFWGKLWEGVKNAI{ct:Amid} | 50% at 142.50 µM (10% at 31.5 µM) (Pig RBC) | 142.50 | 97.675 | GFWGKLWEGVKNAIKKK-NH2 | 146.16 | 154.195 | 50% at 1110 µM (10% at 39.76 µM) (Pig RBC) | [98] |
| **Melittin** | Honeybee, Apis mellifera | GIGAVLKVLTTGLPALISWIKRKRQQ{ct:Amid} | 50% at 7.9 µg/mL (human RBC); 8.25 µM (goat RBC); 0.59 ± 0.04 µM (chicken RBC) | 4.59 | 31.735 | GLPALISWIKRKRQQG{ct:Amid} | 113.26 | 199.537 | 300 times Less hemolytic | [99] |
| **Melittin** | Honeybee, Apis mellifera | GIGAVLKVLTTGLPALISWIKRKRQQ{ct:Amid} | 50% at 7.9 µg/mL (human RBC); 8.25 µM (goat RBC); 0.59 ± 0.04 µM (chicken RBC) | 4.59 | 31.735 | GLKKLISWIKRAAQQG{ct:Amid} | 130.73 | 262.077 | Less hemolytic | [99] |

| | | | | | | | | | | |
|---|---|---|---|---|---|---|---|---|---|---|
| **OH-CATH30** | King cobra, Ophiophagus hannah | KFFKKLKNSVKKRAKKFFKKPRVIGVSIPF | Low hemolytic (Human RBCs, 4 h) | 70.73 | 61.638 | K{d}F{d}F{d}K{d}K{d}L{d}K{d}K{d}A{d}V{d}K{d}K{d}G{d}F{d}K{d}K{d}F{d}A{d}K{d}V{d} | 192.92 | 130.038 | Low hemolytic (Human RBCs, 4 h) | [100] |
| **VmCT1** | Scorpion, Vaejovis mexicanus smithi | FLGALWNVAKSVF{ct:Amid} | 12% hemolysis at 50 µM (Human RBC) | 12.69 | 17.873 | FLKALWNVAKSVF{ct:Amid} | 54.96 | 23.193 | <12% hemolysis at 1.56–6.25 µM (Human RBC) | [101] |
| **VmCT1** | Scorpion, Vaejovis mexicanus smithi | FLGALWNVAKSVF{ct:Amid} | 12% hemolysis at 50 µM (Human RBC) | 12.69 | 17.873 | FLGALWKVAKSVF{ct:Amid} | 50.45 | 27.909 | <12% hemolysis at 1.56–6.25 µM (Human RBC) | [101] |
| **LyeTx I*** | Brazilian Wolf Spider, L. erythrognatha | IWLTALKFLGKNLGKHLAKQQLAKL{ct:Amid} | 50% at 32.35 µM (MHC = 5.06 µM) (Rabbit RBC) | 32.35 | 24.979 | IWLTKALKFLGKNLGK{ct:Amid} | 188.69 | 118.952 | 50% at 506.50 µM (Rabbit RBC); HC50 = 77.07 ± 4.00 µM | [102,106] |
| **Cupiennin 1a*** | Wandering spider, Cupiennius salei | GFGALFKFLAKKVAKTVAKQAAKQGAKYVVNKQME{ct:Amid} | 50% at 24.4 µM (Human RBC) | 24.39 | 9.668 | GFGALFKFLAKKVAKAVAKQAAKQGAKY-NH2 | 50.73 | 145.31 | Not Reported | [103] |
| **Cupiennin 1a*** | Wandering spider, Cupiennius salei | GFGALFKFLAKKVAKTVAKQAAKQGAKYVVNKQME{ct:Amid} | 50% at 24.4 µM (Human RBC) | 24.39 | 9.668 | GFGALFKFLAKKVAKAVAKQAAK{ct:Amid} | 82.42 | 193.289 | Not Reported | [103] |
| **Cupiennin 1a*** | Wandering spider, Cupiennius salei | GFGALFKFLAKKVAKTVAKQAAKQGAKYVVNKQME{ct:Amid} | 50% at 24.4 µM (Human RBC) | 24.39 | 9.668 | GFGALFKFLAKKVAKAVAK{ct:Amid} | 87.58 | 147.224 | Not Reported | [103] |
| **Pardaxin** | Moses sole fish, Pardachirus marmoratus | GFFALIPKIISSPLFKTLLSAV | 50% at ~ 47-50 µM (Human RBC) | 19.76 | 10.591 | GFFALIPKIISSPLFKTLKK{ct:Amid} | 94.38 | 64.472 | Non-hemolytic | [104] |
| **Pardaxin** | Moses sole fish, Pardachirus marmoratus | GFFALIPKIISSPLFKTLLSAV | 50% at ~ 47-50 µM (Human RBC) | 19.76 | 10.591 | GFFALIPKIISSPLFKTLKKK{ct:Amid} | 92.93 | 63.503 | Non-hemolytic | [105] |

*Asterisks (*) mark native parent scaffolds present in the HemoPImod2 dataset; all 28 engineered analogs are strictly unseen.*
